# Batch-effect correction for foundation-model cell profiling with an image formation model

**DOI:** 10.64898/2026.11.30.770129

**Authors:** Van Nhan Ta, Thi Hong Minh Nguyen

## Abstract

Morphological profiling compares the effects of compounds on cells from fluorescence images, for example to predict mechanisms of action. Foundation models increasingly turn images into embeddings, and a treatment’s profile is the mean of its embeddings. However, identically treated cells imaged on two plates can receive different profiles, a batch effect. To reduce it, we build an image formation model based on Poisson-distributed photoelectron counts, with plate-dependent photon budget, gain, offset, read noise, blur and crosstalk, and use it to re-image JUMP Cell Painting fields as if recorded on other plates. We then fine-tune the channel-adaptive Cell-DINO model with low-rank adapters so that re-imaged tiles keep embeddings close to the original ones. On the BBBC021 test set, the fine-tuned model raised not-same-compound accuracy on raw profiles from 81.6% to 90.6%, more than fine-tuning with standard augmentations in each of three runs (*p* ≤ 0.016 over treatments, although the corrected treatments belong to only three or four compounds), and carried less plate information. When only one step of the re-imaging was used for fine-tuning, no step reproduced the gain of all six steps; the step with fewer photons alone raised this accuracy to 85.4%. Tripling the tiles or using 23 plates instead of 8 changed accuracy by at most one treatment. Two further corrections act on the images and on the profiles, not on the model. First, compared with scaling each image by its own percentiles, per-plate intensity scaling barely changed the embeddings of two frozen Cell-DINO models and OpenPhenom and did not significantly improve any of the four frozen models tested. For the cell-specific models, the image formation model explains this result, because gain, offset and photon budget act on the expected image as per-channel affine maps, which these models already remove by standardisation. Second, the existing normalisation against control wells brought frozen and fine-tuned models to similar not-same-compound accuracy (97.1% to 98.1%), and on this dataset fine-tuning gave no significant further gain after it. On BBBC021, when each plate was centred on only one to three control wells without whitening, the fine-tuned model remained more accurate than the frozen model, including at the level of compounds. On nine JUMP plates not used for training, where every model predicted the mechanism of action with an accuracy of at most 17.5%, the fine-tuned model did not differ significantly from the frozen model.

## 1. INTRODUCTION

Image-based profiling describes the effect of a compound or a genetic change on cell morphology with a numerical vector, called a profile, computed from microscopy images. Perturbations with similar biological effects should receive similar profiles [1]. A profile is computed for each treatment, that is, one compound at one concentration. In deep-learning approaches, a model turns each image into a vector, called an embedding, and the profile of a treatment is the mean embedding of the images of the wells that received the same compound at the same concentration. If the embedding of the same cells changes from plate to plate, the profile changes too; this is called a batch effect. A profiling method is commonly evaluated with compounds of known mechanism of action (MoA), that is, the way a compound acts on cells, such as inhibiting microtubules or damaging DNA. For each treatment the MoA is predicted from the profile alone and compared with the known MoA, and the fraction of treatments predicted correctly is the accuracy of the method. If the profiles reflect morphology, compounds with the same MoA have similar profiles and the accuracy is high. The BBBC021 image set [2, 3] is commonly used to compare methods in this way. It contains MCF-7 breast cancer cells treated for 24 hours with 113 small molecules at eight concentrations and stained for DNA, F-actin and *β*-tubulin [1].

The MoA is predicted by nearest-neighbour matching. The profile of each treatment is compared with the profiles of all other treatments, and the MoA of the most similar profile is taken as the prediction. If every other treatment may serve as the neighbour, however, the accuracy can be high for reasons unrelated to cell morphology. Two rules are therefore commonly used to restrict which treatments may serve as the neighbour. The first rule, not-same-compound (NSC), excludes the other concentrations of the compound being predicted [1], since otherwise the prediction would only need to recognise the compound. The second rule, not-same-compound-or-batch (NSCB), is stricter and also excludes compounds imaged in the same batch [4]. In BBBC021 a batch consists of the plates imaged in the same week. If a method is accurate under NSC but much less accurate under NSCB, it relies partly on two treatments having been imaged in the same batch rather than on cell morphology alone. The drop from NSC to NSCB therefore reflects how much a method relies on the batch effect, although not exactly, because the two rules are computed on different sets of treatments (Section 2.6). Ljosa et al. reported 94% accuracy under NSC [1]. Ando et al. showed that this method reached only 77% under NSCB, whereas their own method reached 96% under NSC and 95% under NSCB [4].

Traditional profiling software first delineates each cell in the image, a step called cell segmentation, and then measures features designed by hand, such as the 453 CellProfiler measurements used by Ljosa et al. [1]. Self-supervised vision foundation models such as DINOv2 [5] and DINOv3 [6] learn image features from unlabelled data. Foundation models skip both segmentation and feature measurement, because they compute embeddings directly from image tiles, square crops of the microscopy images. They are usually applied frozen, that is, with their pretrained weights kept fixed, to compute embeddings for new tasks. These models are pretrained on natural images with three colour channels, red, green and blue. Fluorescence images differ from natural images in that each channel records the light of one stain, and the number and order of the channels follow the staining protocol. When three stains are assigned to the three colour channels, the colour of each pixel is a combination of the three stains, and this combination depends on the channel assignment and has no biological meaning. Cell-DINO [7] and Channel-Adaptive DINO [8] are pretrained with the DINOv2 method on fluorescence images of cells instead of natural images. Channel-Adaptive DINO also takes each channel separately and can therefore be used with any number of channels. However, the random transformations that Cell-DINO applies to the images during training, such as changes of brightness and contrast of each channel or dropping a channel, were chosen empirically and are not derived from an image formation model. Its authors also note that these augmentations are not meant to address batch effects [7].

Apart from the type of image, the imaging process itself makes images of the same cells differ between plates. The intensity of each pixel, the grey level that the camera writes to the image file, depends on the number of photons collected, the gain and offset of the camera, the noise, the blur and the leakage of light between channels. These factors change from plate to plate independently of the cells and produce batch effects. A common remedy is to normalise the profiles against control wells, or to apply batch correction to the profiles, after they have been computed, and this is also done for large foundation models [4, 9, 10]. Arevalo et al. suggested that correcting the raw pixels directly may give better results, but did not test this [9]. Each component of fluorescence image formation, in contrast, has long been modelled. Each photon registered by the camera sensor releases a photoelectron, and the photoelectron count at each pixel has a Poisson distribution, so it fluctuates around its mean; this fluctuation is called shot noise, and its variance equals the mean. The camera electronics add read noise, which has a Gaussian distribution and does not depend on the signal [11]. Blur is described as a convolution with the point spread function [12], and crosstalk as a linear combination of the stains [13]. Bioimaging simulators combine these components with a cell model, the positions of the individual fluorescent molecules, to produce digital images that can be compared directly with recorded images when validating cell models [14]. In representation learning for microscopy images, batch effects have been reduced by normalising within each experimental batch inside the network [15], by forcing two images of the same treatment from different batches to have similar representations [16], by generative models that account for batch effects or confounders [17, 18], and by correcting extracted Cell Painting features [19]. In a different line of work, images degraded by optical simulation have been used to train networks that restore microscopy images [20], and a student model has been distilled from a frozen teacher with the same initialisation so that the embedding of a distorted image is close to that of the clean image [21]. To our knowledge, no study has used an image formation model, with the stain density in the cells as input and imaging parameters that vary between plates, to reduce batch effects in the embeddings of a foundation model. This study uses such an image formation model to simulate the differences between plates and fine-tunes a foundation model to be less sensitive to them.

The main contribution of this study is an image formation model and its use to fine-tune a foundation model. In the image formation model, the photoelectron count at each pixel is a Poisson variable whose mean depends on the photon budget, the blur and the crosstalk. The intensity is the photoelectron count multiplied by the gain, plus an offset and read noise from the electronics, which is Gaussian. These imaging parameters change from plate to plate (Section 2.2, Fig. 2a). The model divides the imaging parameters into two groups. The first group consists of gain, offset and photon budget. On the expected image these parameters act as an affine map, which only changes the brightness and contrast of each channel; the photon budget also sets the shot-noise level (Section 2.4). The second group consists of noise, blur and crosstalk. These parameters do not act as an affine map and change the details of the image. The image formation model is used to re-image JUMP Cell Painting fields as if recorded on other plates, with other photon budgets, blur, crosstalk, illumination and cameras. The re-imaged tiles are used to fine-tune the channel-adaptive Cell-DINO model with low-rank adapters, so that the embedding of each re-imaged tile is close to the embedding of the original tile (Section 2.7). A control run keeps the same fine-tuning but replaces the re-imaged tiles with tiles transformed by the random changes of brightness, contrast, gamma, blur and partial intensity inversion commonly used to train image models. This control is referred to as fine-tuning with standard augmentations.

Beyond this main contribution, this study examines a per-plate scaling of image intensities and uses the image formation model to explain why this scaling does not increase accuracy (Section 2.4). A positive affine map is an affine map with a positive multiplier, so it keeps the order of bright and dark pixels. The standardisation inside cell-specific models removes any positive affine map of each channel, as does per-image percentile scaling. On the expected image, correcting the first group of parameters therefore cannot change the input of these models, however accurate the correction is, except through the pixels that the scaling clips (Section 2.4). The remaining batch effect comes from the second group of parameters or from biological differences between plates. The fine-tuning is designed to reduce the effect of the second group on the embeddings.

Removing the affine map also removes the information about the amount of stain. The supplementary note proves, with proofs formally verified in Lean 4, that a model that gives the same result when the intensity of a channel is multiplied by a positive constant cannot distinguish two fields that differ only in that one has twice the DNA of the other. Cell-specific models have this property. Per-plate scaling keeps this difference, which is one reason this study evaluates it (Section 2.3), although only models that do not standardise each tile receive this difference in their input (Section 2.4).

The three corrections act at three different steps of the profiling pipeline (Fig. 2d). Per-plate intensity scaling acts *on the images*, fine-tuning acts *on the model*, and normalising the profiles against the dimethyl sulfoxide (DMSO) control wells of each plate acts *on the profiles*. Each correction replaces one step of the same profiling pipeline and is compared with the default choice at that step (Section 2.6). The training set is JUMP Cell Painting and the test set is BBBC021; all three corrections are evaluated on the test set. The fine-tuned model is also evaluated on nine CPJUMP1 plates not used for training (Section 2.8). The experiments use frozen natural-image models (ResNet-50, DINOv2 and DINOv3 at three sizes), cell-specific models (three Cell-DINO models and the masked autoencoder OpenPhenom) and two ways of presenting the stains to the model. Each correction is judged by the accuracy of MoA prediction and by the amount of plate information that remains in the embeddings.

On the BBBC021 test set, fine-tuning with re-imaged tiles raised the NSC accuracy of the channel-adaptive Cell-DINO model on raw profiles from 81.6% to 90.6%, more than fine-tuning with standard augmentations in all three training runs, although the corrected treatments belong to only three or four compounds, and lowered the plate accuracy from 63.5% to 57.1%, whereas the batch accuracy did not decrease. With a training set three times larger or drawn from 23 plates, accuracy differed from the original set by at most one treatment. When the control pipeline scaled the tile after the standard augmentations, as the re-imaging pipeline does, its NSC accuracy remained 83.5%. When only one step of the re-imaging was used for fine-tuning, no step reproduced the gain of all six steps. Per-plate intensity scaling barely changed the embeddings of the three cell-specific models tested, with median cosine similarities of 0.999 to 1.000, and did not significantly improve the accuracy of any frozen model tested; for DINOv2 ViT-B/14 in the colour mode it even lowered NSCB accuracy. Pooled typical variation normalisation (pooled TVN), the normalisation of the profiles against control wells (Section 2.6), raised NSCB accuracy in all 18 frozen configurations and brought the best models to 97% to 98% under NSC; after pooled TVN, the fine-tuned model differed from the frozen model by only one or two treatments, so on BBBC021 a benefit of fine-tuning once the profiles are normalised against control wells has not been shown. On BBBC021, when each plate was centred on only one to three of its six DMSO wells, without whitening, fine-tuning raised the mean NSC accuracy by 3.9 to 4.6 points over the frozen model, significantly at the level of compounds. On nine CPJUMP1 plates not used for training, the MoA accuracy of every model was at most 17.5%, and the fine-tuned model did not differ significantly from the frozen model at the level of compounds (Section 3.2).

## 2. DATA AND METHODS

### 2.1. Data

This study uses two fluorescence microscopy datasets. The training set is the CPJUMP1 dataset of JUMP Cell Painting, used only to fine-tune the foundation model. The test set is BBBC021, used to evaluate every method. Nine CPJUMP1 plates outside the original set are also used to evaluate the fine-tuned models; they are called the CPJUMP1 test plates and are described at the end of the part of this section on CPJUMP1. CPJUMP1 is used for fine-tuning because on its images the estimate of the gain, which the first step of re-imaging needs, is consistent between plates (Section 2.7). No BBBC021 image is used for fine-tuning. The two datasets differ in stains and cell lines. CPJUMP1 has no *β*-tubulin channel, and its cells are A549 and U2OS instead of MCF-7. Fine-tuning is still applicable, for two reasons. The model receives each channel separately, so it does not need the same set of stains. The fine-tuning only makes the embeddings change less with the differences between a tile and its own re-imaged copy, and these differences come from the imaging parameters that the re-imaging simulates, not from the cells. Whether fine-tuning on CPJUMP1 images makes the embeddings of BBBC021 images depend less on the plate is tested directly on BBBC021.

CPJUMP1 (cpg0000) is the pilot dataset of the JUMP Cell Painting Consortium, with 303 compounds and 160 genes perturbed in A549 and U2OS cells [22], released under a CC0 licence through the Cell Painting Gallery [23, 24]. The main JUMP dataset (cpg0016) profiles 115,796 compounds in U2OS cells [25]; according to the Cell Painting Gallery, it also covers more than 15,000 genes and more than 8 million images [24]. The cells are stained with the Cell Painting protocol, so every field has five channels, in the order DNA, endoplasmic reticulum, RNA, actin with Golgi and plasma membrane, and mitochondria. Each channel is a 1080×1080 pixel image stored as 16-bit integers. Each plate has 384 wells, and each compound plate has 64 DMSO wells. On 20 of the 24 compound plates described below, each well is imaged in 9 fields, that is, 3,456 fields per plate. The four plates BR00117015, BR00117016, BR00117017 and BR00117019 have 16 fields per well. The first batch of CPJUMP1 has 24 compound plates, 16 with A549 cells and 8 with U2OS cells. According to the CPJUMP1 experiment table [22], 8 of these 24 plates have an anomaly in the WGA stain and 2 in the MitoTracker stain. WGA stains the Golgi apparatus and plasma membrane in the fourth channel, and MitoTracker stains the mitochondria in the fifth. Six of the eight plates of the original set described below have an anomaly. These plates are still used, because the fine-tuning only compares a tile with its own re-imaged copy and uses no labels, and the gain is estimated on the DNA channel, which has no anomaly on any plate. The effect of these anomalies on fine-tuning was not tested separately.

Training tiles are taken in the same way in every set below. On each plate, a number of fields are chosen uniformly at random from all of its wells. From each field, 18 tiles of 256×256 pixels are taken at random positions, and the six with the highest mean DNA intensity, which usually contain the most nuclei, are kept, so that the training tiles contain cells rather than only background. In addition, eight DMSO fields of each plate, each from a different DMSO well so that the estimate does not depend on one well, are used to estimate the gain and offset of that plate (Section 2.7).

The main fine-tuning experiment uses the *original set*, eight compound plates of the first batch (BR00116991 to BR00116995 and BR00117008 to BR00117010) with 96 fields per plate, about 2.8% of the fields of a plate, that is, 4,608 tiles in five channels, six from each field. Of these eight plates, six contain A549 cells and two contain U2OS cells; five were treated for 24 hours and three for 48 hours; six were seeded at 100% and two at 80% of the standard density. Plates BR00116991 to BR00116995 have an anomaly in the WGA stain, and plate BR00117010 in the MitoTracker stain. The number of fields per plate, 96, was chosen according to the computing resources available when the main experiment was run. It was set once before any result was obtained and was not tuned on the results. In the original set, the 96 fields of each plate come from 82 to 91 different wells, and the 768 fields of the eight plates cover 264 of the 303 compounds together with 126 DMSO fields; no compound accounts for more than 9 fields.

To test whether the results depend on the size and diversity of the training set (Section 2.7), three larger sets are taken in the same way. The *double set* and the *triple set* use 192 and 288 fields per plate of the same eight plates (9,216 and 13,824 tiles). The *23-plate set* uses every compound plate of the first batch except BR00117011, with 100 fields per plate (13,800 tiles, close to the triple set). These plates comprise 16 A549 and 7 U2OS plates, treated for 24 or 48 hours. Compared with the original set, the 23-plate set adds the seeding density of 120% and four plates of A549 cells expressing Cas9. The original, double and triple sets use the same eight plates, so they differ only in the number of tiles. The 23-plate set has nearly as many tiles as the triple set but takes them from more plates, so compared with the triple set it differs only in diversity.

Plate BR00117011 (U2OS cells, treated for 48 hours) is not used for training in any set. It was chosen because it is not in the original set and has no anomaly in the experiment table; among the plates that meet both conditions, it is the first by plate barcode. A total of 288 tiles from 48 of its fields are held out to test whether, on a plate not used for training, the embeddings of a tile and of its re-imaged copy stay as close as on the training plates. This validation set is used only for monitoring, not for model selection.

Nine other compound plates of the first batch serve as the CPJUMP1 test plates (Section 2.8). None of these nine plates belongs to the original set, and the models evaluated on them were trained on the original set only. The nine plates form three groups by cell line and treatment time, four plates of A549 cells treated for 48 hours (BR00117015, BR00117016, BR00117017 and BR00117019), three plates of U2OS cells treated for 24 hours (BR00117024, BR00117025 and BR00117026) and two plates of U2OS cells treated for 48 hours (BR00117012 and BR00117013). All nine plates were seeded at the standard density. According to the experiment table, the three U2OS plates treated for 24 hours have an anomaly in the WGA stain, and plate BR00117013 has an anomaly in the MitoTracker stain. All compound plates of CPJUMP1 share one plate layout, with 320 compound wells and 64 DMSO wells, so the test plates contain the same compounds, in the same well positions, as the plates of the original set. The CPJUMP1 test plates are therefore plates not used for training from the same dataset and the same batch, not an independent dataset.

BBBC021 contains 13,200 fields of view on 55 plates, each field imaged in three channels [26], for the DNA, *β*-tubulin and F-actin stains of MCF-7 breast cancer cells [1]. The plate names give the week of imaging, and the plates fall into ten weekly batches. MoA labels exist for 103 treatments from 38 compounds in 12 MoA classes [1]. This study uses 3,848 fields, namely the 2,528 fields of the 103 labelled treatments and the 1,320 fields of the DMSO control wells on the same plates. The remaining fields belong to treatments without an MoA label, so they cannot be used to score MoA predictions. Each plate has six DMSO wells with four fields each. Each image has 1024×1280 pixels and is stored as 16-bit integers, but every value is a multiple of 16, so the camera effectively records 12 bits. On BBBC021 images the measurement of the gain does not give consistent results (Section 2.2). MoA labels are not used for training or for choosing any parameter; they are used only at the end to score the MoA predictions.

### 2.2. Image formation model

The image formation model below rests on three assumptions about imaging, Assumptions 1 to 3; Assumption 4, about biology, is used when plates are compared. These assumptions are not perfect, because each ignores some physical or biological effects. The ignored effects are stated right after each assumption. The image formation model is therefore only an approximation. The purpose of the assumptions is to keep the main factors that make images differ between plates, so that the model is simple enough for the analysis in the following sections.

#### Assumption 1

(Linear fluorescence). *The light a stain emits at each point is proportional to the stain density at that point, with a proportionality factor that depends only on how each channel is imaged, such as the lamp power and the exposure time*.

This assumption ignores three effects that make the light no longer proportional to the stain density, namely quenching when the dye is very concentrated, photobleaching as the dye is gradually destroyed by the excitation light, and dye saturation under a very strong lamp. It also ignores uneven illumination, which makes the proportionality factor depend on position; the fine-tuning of Section 2.7 simulates this effect.

#### Assumption 2

(Linear optics). *The image of the sample is the sum of the images of its points; every point is blurred into the same shape at every position, and each channel receives a fixed fraction of the light from the other stains*.

This assumption ignores blur that changes across the field and strong light scattering in the sample.

#### Assumption 3

(Independent photon counting, linear camera). *Photons reach the sensor at random and independently of each other, and each photon registered by the sensor releases one photoelectron. The camera converts the photoelectron count into grey levels by a linear relation that includes independent electronic noise*.

This assumption ignores two limits of the camera. The first is saturation. The camera records each pixel as an integer that cannot exceed a maximum value; for BBBC021 this value is 65,520 in the image file, that is, 4,095 from the 12-bit converter multiplied by 16 (Section 2.1). A pixel that receives more light is still recorded as this maximum, so the linear relation fails at such pixels. In the six sample images of Fig. 1 the brightest pixel is 27,104, below half of this maximum. The image formation model therefore ignores saturation, although the absence of saturated pixels has been checked only on these six sample images. The second limit is quantisation, the rounding of values. BBBC021 images contain only multiples of 16 (Section 2.1), so each value is rounded to the nearest multiple of 16, with an error spread evenly between −8 and 8 grey levels. The standard deviation of this error is 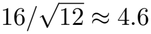 grey levels, small compared with the variation of the signal within cells, so the image formation model ignores it. In BBBC021 images the noise in dark background regions has a standard deviation of 32 grey levels or more (end of this section), so the rounding error is also small compared with the noise. The assumption also ignores dark current, photoelectrons generated by heat without any light, and small differences in gain and offset between the pixels of the sensor.

**Fig. 1.**
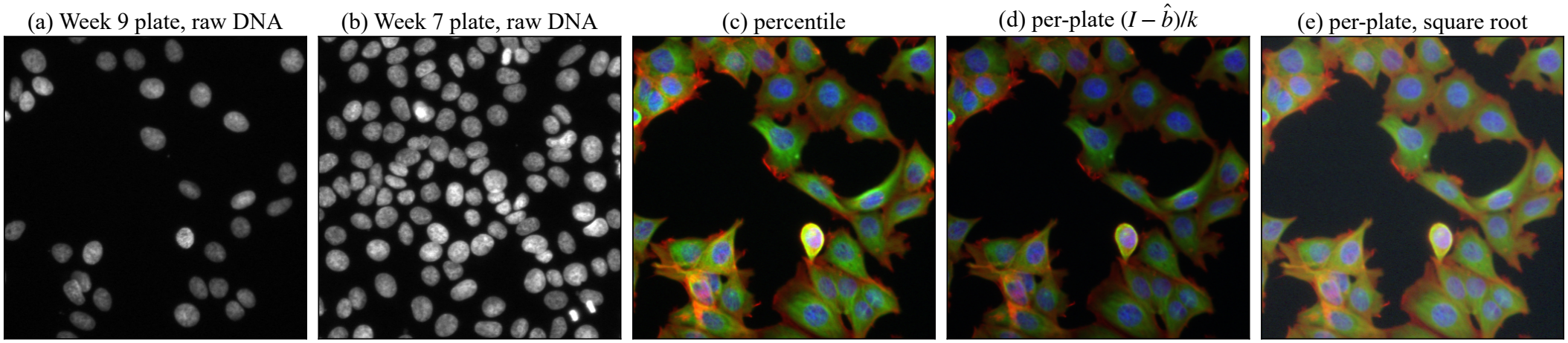
Example BBBC021 fields [2, 3], centre crops of 480×480 pixels. (a, b) Raw DNA channel of a DMSO well on the plates with the lowest and the highest DMSO level *k* of DNA (Week 9 and Week 7), shown with the same grey range. The brighter plate also has more cells, so the difference between plates is not only optical. (c–e) One Week 9 DMSO field after the three scalings of Section 2.3, namely (c) percentile scaling, (d) per-plate scaling and (e) its square-root version, with actin in red, *β*-tubulin in green and DNA in blue. Apart from clipped pixels, percentile and per-plate scaling differ only by an affine map of each channel, whereas the square root lifts small values more than large ones, so that in the square-root image the background and dim regions are brighter than under the other two scalings.

**Fig. 2.**
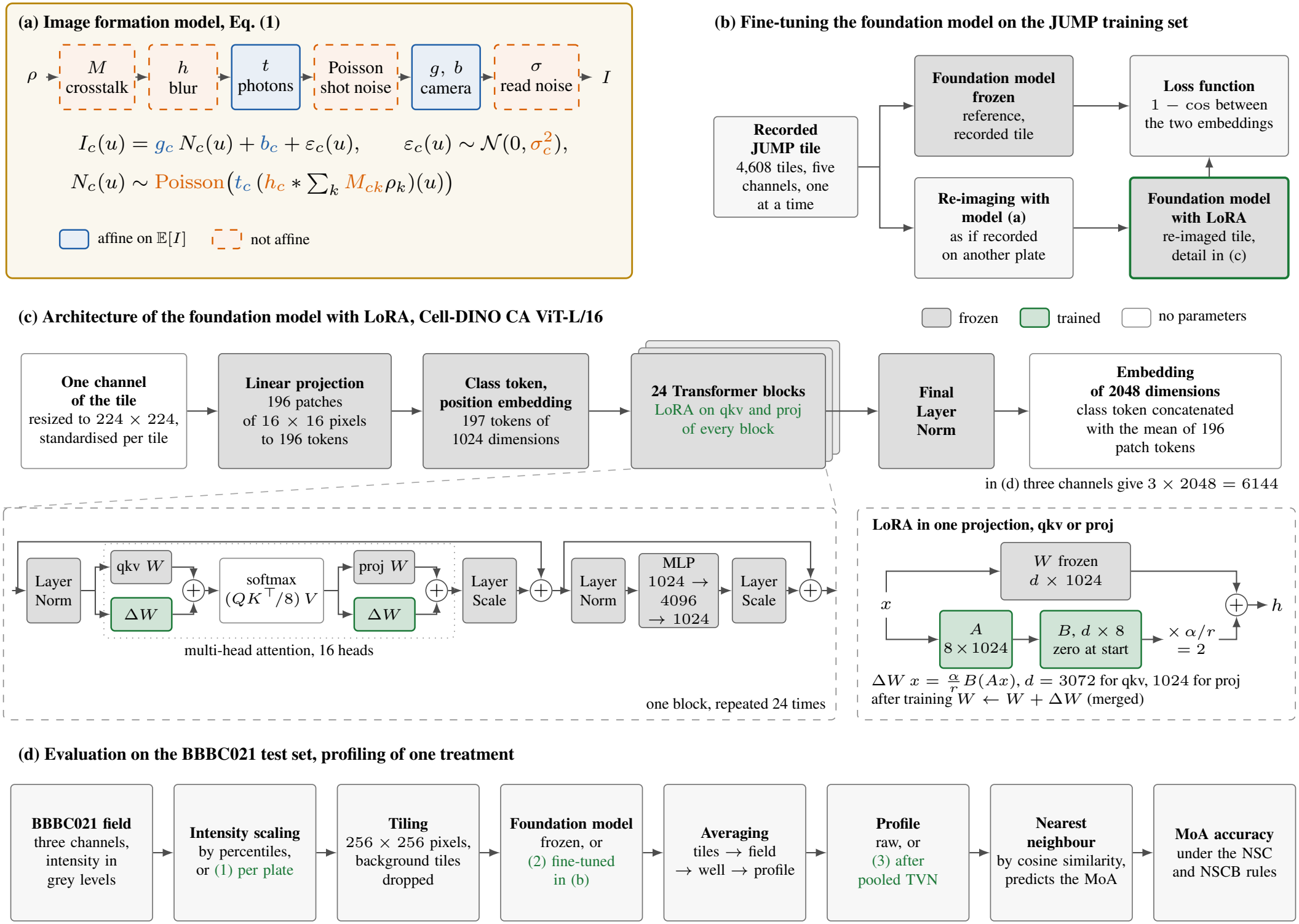
(a) Image formation model, the basis of this work. Solid boxes are parameters that act as an affine map on the expected image, dashed boxes are parameters that do not. Below the boxes is Eq. (1), with each parameter in the colour of its box. The model describes how every fluorescence image is formed, including BBBC021 and JUMP images; it is used to re-image tiles in (b) and is the basis of choice (1) in (d). (b) Fine-tuning of the foundation model on the JUMP training set. The frozen reference model computes the embedding of the recorded tile, the model with LoRA computes the embedding of the tile re-imaged with model (a), and only the LoRA parameters are trained. (c) Architecture of the model with LoRA in (b); the reference model has the same architecture without LoRA. LayerNorm is layer normalisation, LayerScale multiplies the output by a learned factor per dimension, and the two paths above the block add the outputs of attention and of the two-layer network to the token that entered them. After training, Δ*W* is merged into *W*, and the model with these new weights is choice (2) in (d). Details of (b) and (c) are given in Section 2.7. (d) Evaluation on the BBBC021 test set, that is, profiling of one treatment. In each box the default choice comes first; the alternative in green, numbered (1), (2) or (3), is one of three corrections at distinct steps (Section 2.6). The per-tile standardisation of the cell-specific models removes the affine map of each channel, so intensity correction changes their input only through clipped pixels; the non-affine parameters remain in the image, and fine-tuning is designed to reduce their effect on the embeddings.

#### Assumption 4

(Plate-independent biology). *For a given treatment, the stain density ρ has the same distribution on every plate*.

This assumption ignores biological batch effects, such as differences in seeding density, so the theoretical results in Section 2.4 and in the supplementary note concern only the part of the batch effect produced by imaging.

Assumptions 1 to 3 lead to the following image formation model. For channel *c* and pixel *u*, the intensity *I*_*c*_(*u*), the value at that pixel before it is rounded for storage in the image file (Assumption 3), is

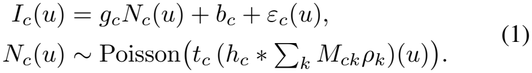

The intensity is the grey level that the analogue-to-digital converter of the camera writes to the image file after the charge of the *N*_*c*_(*u*) photoelectrons has been read out and amplified; it is correlated with, but not equal to, the photoelectron count [27].

In (1), the index *k* runs over the stains and the index *c* over the channels of the microscope. Each channel is designed to collect the light of one stain; in BBBC021, for example, the actin channel collects the light of the stain bound to F-actin. The quantity *ρ*_*k*_(*u*) ≥ 0 is the density of stain *k* at pixel *u*, the amount of stain in the area of the sample recorded by pixel *u*, and *t*_*c*_ > 0, called the photon budget, is the mean number of photoelectrons per unit of stain; it combines the proportionality factor of Assumption 1 with the fraction of the light that the microscope collects and the sensor registers. The point spread function *h*_*c*_ ≥ 0 describes the blur, which is modelled as a convolution with this function [12]. The coefficient *M*_*ck*_ ≥ 0 is the fraction of the light of stain *k* that reaches channel *c*; *M*_*ck*_ is large when *k* is the stain that channel *c* is designed to collect and small for the other stains. The small part of the light of the other stains that reaches channel *c* is called crosstalk. The sum ∑_*k*_ *M*_*ck*_*ρ*_*k*_ is the linear mixing model commonly used to separate stains with overlapping spectra [13]. Both *h*_*c*_ and *M* come from Assumption 2.

By Assumption 3, the photoelectron count *N*_*c*_(*u*) is Poisson distributed [11] and independent across pixels given *ρ*. In the conversion to grey levels, the gain *g*_*c*_ > 0 is the number of grey levels per photoelectron; the offset *b*_*c*_ is a grey level that the camera adds so that values are never negative, that is, the mean grey level without any light; and the read noise 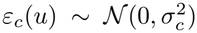 is noise added by the electronics when the charge is read out, independent of the photoelectron count *N*_*c*_(*u*) and independent across pixels. The imaging parameters *θ* = (*g, b, σ, t, h, M*) vary between plates, whereas *ρ* carries the biological signal. The model treats these parameters as constant across the fields of one plate; the per-plate scaling (Section 2.3) and the per-plate gain estimate (Section 2.7) rely on this. This ignores, for example, focus that varies between fields under autofocus.

Of the imaging parameters, the gain *g*_*c*_ can be measured directly from the images. By (1), *EI*_*c*_(*u*) = *g*_*c*_ *EN*_*c*_(*u*) + *b*_*c*_ and Var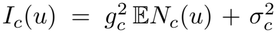, because *N*_*c*_(*u*) and *ε*_*c*_(*u*) are independent and the variance of a Poisson distribution equals its mean. Eliminating *EN*_*c*_(*u*) between these two equalities gives

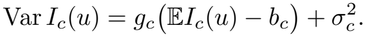

The variance therefore grows linearly with the mean, with slope *g*_*c*_; this line is the photon transfer curve. An image gives each pixel only one value, so the variance of a single pixel cannot be computed. In a flat region the pixels share the same expected value, so the mean and variance of the pixels in the region estimate *EI*_*c*_(*u*) and Var *I*_*c*_(*u*), and each flat region gives one point on this line. Applied to two sample DMSO fields of BBBC021, this measurement gave 0.13 to 8.1 grey levels per photoelectron, and the DNA channel gave 8.1 on one plate and 0.76 on the other, although the gain is a property of the camera. The cause has not been identified. Rounding to steps of 16 grey levels does not explain this result. In the darkest 20% of the pixels the noise has a standard deviation of 32 to 101 grey levels, 2 to 6 times the rounding step, so the rounding error adds only about 16^2^*/*12 ≈ 21 to the variance and does not change the slope. The experiments on BBBC021 therefore do not estimate *g*_*c*_. Instead they use the per-plate scaling of Section 2.3, which needs only images of the DMSO wells. On the JUMP images, this measurement is used to estimate the gain for the re-imaging (Section 2.7).

### 2.3. Intensity scaling

The scalings in this section are applied to the images of the BBBC021 test set. The scalings are computed separately for each channel. In this section and the next, the channel index is dropped for brevity and an index *f* denotes the field, that is, *I*_*f*_ (*u*) is the intensity *I*_*c*_(*u*) of (1) at pixel *u* of field *f*. Let *Q*_*p*_(*A*) be the *p*th percentile of a set of values *A*, the value below which *p*% of the elements of *A* lie, and let 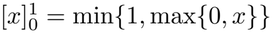 denote clipping to [0, 1].

#### Definition 1

(Percentile scaling). For a field *f*, let *q*_1_ = *Q*_1_ ({*I*_*f*_ (*u*)| *u* ∈ *f*}) and *q*_99.9_ = *Q*_99.9_ ({*I*_*f*_ (*u*)| *u* ∈ *f*}) be the 1st and 99.9th percentiles of the values of all pixels *u* of field *f*. The percentile-scaled image is

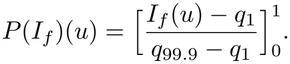

Percentile scaling is the default (Fig. 1c). It gives the same result when every pixel of the field is multiplied by the same positive constant or shifted by the same constant (Section 2.4), so it removes the information about differences in intensity between fields. For example, after this scaling two fields, one with twice the DNA of the other, can no longer be told apart. We therefore also evaluate a per-plate scaling. It applies one scaling to all fields of a plate, so it keeps the differences in intensity between the fields of a plate. This scaling rests on the image formation model (1). Subtracting the background level 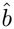 removes the offset b, and dividing by the DMSO level k removes the gain g and the photon budget t of the plate (Lemma 1). For a plate, let D be the set of its 24 DMSO fields (6 wells with 4 fields each), D* the set of the 1,320 DMSO fields of all 55 plates, |f| = 1024 × 1280 the number of pixels of a field, and S_f_ a set of 20,000 pixels drawn at random from DMSO field f, about 1.5% of its pixels, used to reduce computation.

#### Definition 2

(Per-plate scaling). The background level 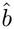 estimates the offset *b* of (1) from the darkest pixels of the DMSO fields; these pixels are background without stain, so by (1) their expected value is *b*. The DMSO level *k* is the median, over the DMSO fields of the plate, of the mean intensity of a field after background subtraction. They are computed as

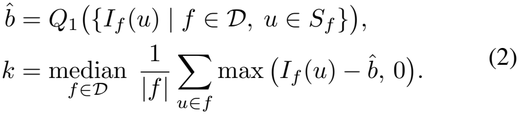

With *y*_*f*_ (*u*) = max 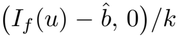and one number *y*_max_ common to all 55 plates, the per-plate scaled image is

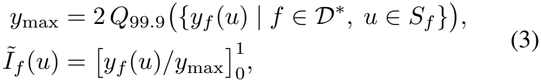

and its square-root version is 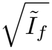(Fig. 1d and e).

#### Lemma 1

(Meaning of the DMSO level). *By Assumptions 1 to 3*, *E*[*I*_*f*_ (*u*)] = *g t s*_*f*_ (*u*) + *b, where s*_*f*_ (*u*) = (*h*\* ∑_*k*_ *M*_*k*_*ρ*_*k*_) (*u*) ≥ 0 *is the stain signal after blur and crosstalk. If I*_*f*_ *is replaced by its expectation, that is, noise is ignored*, 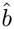 *equals the offset b and* 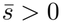, *then the DMSO level k and the image y*_*f*_ *after division by k (Definition 2) are*

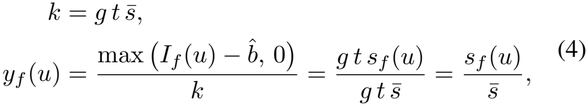

*where* 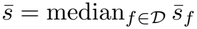 *and* 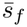 *is the mean of s*_*f*_ *over field f. Hence y*_*f*_ *does not depend on the gain g or the photon budget t of the plate*.

*Proof*. If *I*_*f*_ = *g t s*_*f*_ + *b* and 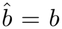, then max 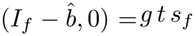 because *s*_*f*_ ≥ 0. Its mean over field *f* is 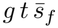, and since *g t* > 0 is a constant of the plate, the median over *D* is 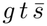. Substituting max 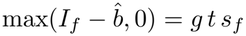 and 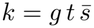 into the definition of *y*_*f*_, the factor *g t* cancels between numerator and denominator, leaving 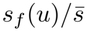.

In (4), division by *k* removes *g* and *t* but not *h* and *M*, because *h* and *M* sit inside *s*_*f*_ and 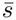. Under Assumption 4 for the DMSO wells, 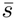 depends on the plate only through *h* and *M*. After division by *k*, the mean of *y* over a DMSO field is about 1, and in a well with twice the DNA, *y* in the DNA channel is about 2, so the biological ratio is preserved.

Division by *y*_max_ only brings the values into [0, 1], the range the models receive; since *y*_max_ is common to all plates, this step does not change the ratios between pixels, except at pixels clipped to 1. Multiplying by 2 makes *y*_max_ twice the near-maximal value of *y* over the DMSO fields, so that treated wells brighter than the DMSO wells, for example when a drug holds most cells at the stage after DNA duplication, are not clipped to 1. The factor 2 is not derived from theory; it is a fixed choice, set once and not tuned on the results. In a check on two DMSO fields, using the sample *S*_*f*_ instead of all pixels changed 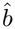 by at most one quantisation step (16 grey levels) and the 99.9th percentile by less than 2.5%.

The square root, like the Anscombe transformation, makes the variance of Poisson counts nearly independent of the mean count [28]. Ignoring read noise, 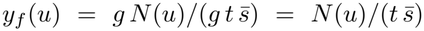. For *N~* Poisson(*λ*) with *λ* not too small, the variance of 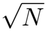 is close to 1*/*4, so

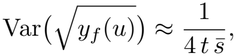

the same at bright and dim pixels of one plate. The square-root version therefore tests whether making the noise level equal across pixels changes the results. This noise level still depends on the photon budget *t*, so it still differs between plates; the scaling does not remove noise (Section 2.4).

### 2.4. Scope of intensity correction

Under (1), *E*[*I*_*c*_] = *g*_*c*_*t*_*c*_ (*h*_*c*_ ∗ ∑_*k*_ *M*_*ck*_*ρ*_*k*_) + *b*_*c*_, so the gain *g*_*c*_, the offset *b*_*c*_ and the photon budget *t*_*c*_ act on the expected image as a positive affine map *x* ↦ *ax*+*d* with *a* > 0 of each channel, whereas the noise, the point spread function and the crosstalk do not. Percentile scaling (Definition 1) removes this affine map. If every pixel of a field is transformed from *I*_*f*_ to *aI*_*f*_ +*d* with *a* > 0, the order of bright and dark pixels is unchanged, so the 1st and 99.9th percentiles become *aq*_1_ + *d* and *aq*_99.9_ + *d*. Substituting into the scaling formula gives

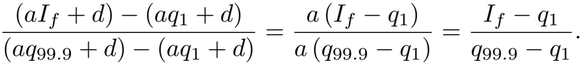

The numbers *a* and *d* cancel, so after scaling the expected image no longer depends on the gain, offset or photon budget of the plate. Differences between plates caused by blur and crosstalk remain, and the difference in noise is discussed at the end of this section. The per-tile standardisation of Cell-DINO and the per-image standardisation of OpenPhenom also remove this affine map. Let *I* be one channel of a tile or image, *Ī* the mean and sd(*I*) the standard deviation of its pixels; standardisation maps *I* to (*I*− *Ī*)*/*sd(*I*). When every pixel becomes *aI* + *d*, the mean becomes *aĪ* + *d*, and the standard deviation becomes *a* sd(*I*) because *a* > 0. Hence

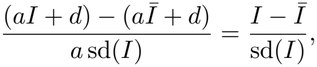

and the input of the model is unchanged.

Per-plate scaling gives 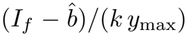 (Definition 2), which is also a positive affine map *aI*_*f*_ + *d* of the field, with 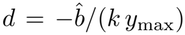. After the standardisation of Cell-DINO and OpenPhenom, *a* and *d* are gone, so in a tile where neither scaling clips a pixel to 0 or 1, the cell-specific models receive the same input under per-plate scaling as under percentile scaling. Clipped pixels change the mean and standard deviation of the whole tile, so they can change the input at every pixel of the tile. Both scalings clip some pixels by construction. Percentile scaling clips the pixels below the 1st and above the 99.9th percentile of each field, about 1.1% of its pixels, and per-plate scaling clips the pixels below 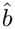 and those scaled above 1. In practice the two inputs are therefore close but not identical, and Section 3.3 measures the difference on the embeddings.

The square-root version and the natural-image models are the two exceptions. The square-root version does not have the form *aI* + *d*, so it changes the input of every model (Fig. 3). The natural-image models standardise their input with a fixed mean and standard deviation from their pretraining data, not those of the tile itself, so they cannot remove *a* and *d*; for these models the per-plate and percentile-scaled images still differ in brightness and contrast. Even so, no processing of the images, including the per-plate scaling or the square root, can add information about the treatment beyond the raw image together with the DMSO images that the processing uses (Theorem 1 of the supplementary note, based on Blackwell’s theorem on the comparison of experiments [29]). A correction can only help a particular model to use information that is already in the image. Proposition 1 and Theorems 1 and 2 of the supplementary note are formally verified in Lean 4 with the Mathlib library, for finite image spaces; Lemma 1 and Corollary 1 of the note are not.

**Fig. 3.**
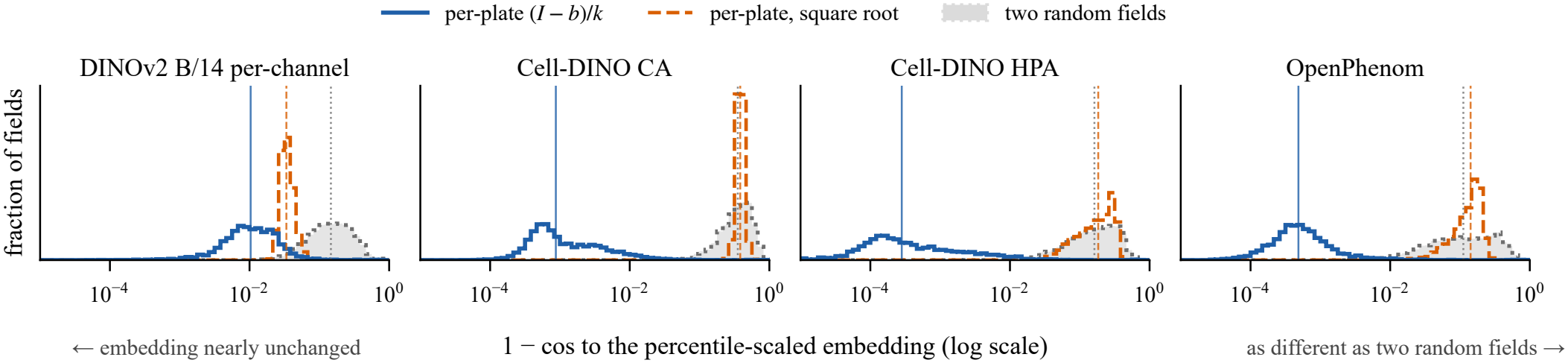
Effect of the per-plate scaling on the embeddings of the 3,848 fields (Section 2.4). Each panel is one model. The solid and dashed curves are distributions of 1 − cos between the embedding of a field under per-plate scaling (solid) or its square root (dashed) and the embedding of the same field under percentile scaling. The shaded area is 1 − cos between two different, randomly paired fields, both percentile-scaled. The vertical axis is the fraction of fields in each interval of the horizontal axis, which has 60 intervals of equal length on a log scale. Vertical lines are medians; median cosine similarities under per-plate scaling are 0.990 for DINOv2 ViT-B/14 per channel, 0.999 for the channel-adaptive Cell-DINO model, 1.000 for HPA and 0.9995 for OpenPhenom.

The photon budget *t*_*c*_ has a second effect, on the shot noise. The photoelectron count *N*_*c*_(*u*) has mean *λ* =*t*_*c*_ (*h*_*c*_ ∗∑_*k*_ *M*_*ck*_*ρ*_*k*_)(*u*) and, being Poisson, standard deviation 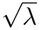. The ratio of shot noise to signal is therefore 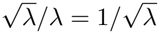, and it falls as the photon budget rises. Every affine map above, namely percentile scaling, per-plate scaling and per-tile standardisation, divides signal and noise by the same number and so leaves this ratio unchanged. After per-plate scaling the plates have the same mean brightness, but a plate with a low photon budget still has noisier images. In short, the scalings remove only the effect of *g, b* and *t* on the expected image; noise, blur and crosstalk remain in the image. The re-imaging simulates noise, blur and crosstalk, with the difference in noise produced by lowering the photon budget (step 5), and the fine-tuning makes the embedding depend less on them (Section 2.7).

Removing the affine map can also remove information about whether the cells have duplicated their DNA. Before division, a cell duplicates its DNA, so after duplication its nucleus holds twice as much DNA. By Assumption 1, if there is no crosstalk between the DNA channel and the other channels in either direction, the part of the expected DNA-channel intensity of that nucleus above the offset is therefore also twice as large, and the other channels do not change. Consider two fields on the same plate with identical shapes that differ only in that every nucleus of the second field has duplicated its DNA. In the expected image, the DNA-channel intensity *I*_2_ of every pixel of the second field and the intensity *I*_1_ of the corresponding pixel of the first satisfy *I*_2_− *b* = 2 (*I*_1_− *b*), that is, *I*_2_ = 2*I*_1_− *b*. This is a positive affine map with *a* = 2 and *d* = −*b*. Percentile scaling and the standardisation of Cell-DINO and OpenPhenom remove this affine map, so the model receives the same input for both fields and cannot distinguish them (Theorem 2 of the supplementary note). The example concerns the expected image; the recorded images of the two fields also differ in their noise. Per-plate scaling keeps the twofold difference between the fields, but only models that do not standardise each tile, such as the natural-image models, receive this difference in their input.

### 2.5. Field embeddings

This section and Section 2.6 concern only the images of the BBBC021 test set; the images of the JUMP training set are processed as described in Section 2.7, and those of the CPJUMP1 test plates in Section 2.8. Each field is divided into non-overlapping tiles of 256×256 pixels at native resolution, so a field of 1024×1280 pixels gives 20 tiles. Tiles that contain only background and no cells are discarded, because their embeddings carry no information about cells but would still enter the mean that forms the profile. The DNA channel is used to detect these tiles, because DNA lies in the nucleus and this channel is bright only where cells are. A DNA pixel is counted as nuclear if its value after percentile scaling (Section 2.3) exceeds 0.2. A tile is kept if at least 1% of its pixels, that is, about 655 pixels, are nuclear; the other tiles are discarded. This rule has one exception. If no tile of a field reaches the threshold, the rule would discard every tile and the field would have no embedding, so in that case all tiles of the field are kept. Tiles are always selected on the percentile-scaled image, even when the model receives per-plate scaled images, so that the scalings are compared on the same tiles and differences between them come only from the scaling. Before entering the model, each tile is resized from 256 × 256 to 224 × 224 pixels by bilinear interpolation with antialiasing. Two models are exceptions to this tile size. The Cell Painting model uses tiles of 128×128 pixels at native resolution, the size used in its pretraining, so a field gives 80 tiles; these tiles are selected by the same rule and are not resized. OpenPhenom receives tiles of 256×256 pixels, also without resizing.

In this section all models are used frozen, that is, with their published weights unchanged; fine-tuning is described in Section 2.7. The natural-image models are DINOv2 ViT-S/14, ViT-B/14 and ViT-L/14 [5], DINOv3 ViT-S/16, ViT-

B/16 and ViT-L/16 pretrained on the LVD-1689M collection [6], and a ResNet-50 trained with labels on ImageNet-1k with the A1 procedure of Wightman et al. (checkpoint `resnet50.a1_in1k`) [30]. These models were taken from the timm library [31]. Their inputs are standardised with the mean and standard deviation of their pretraining data. There are four cell-specific models, three Cell-DINO models and OpenPhenom (next paragraph). The channel-adaptive Cell-DINO model (CA in the tables) is Channel-Adaptive DINO ViT-L/16, trained on single channels of cell images and called DINO-BoC in the original publication [8]. The HPA model is Cell-DINO ViT-L/16, trained on fields of the Human Protein Atlas (HPA) [7]. The Cell Painting model (CP in the tables) is Cell-DINO ViT-S/8, trained on Cell Painting images [7]. In the original evaluation on HPA images, Cell-DINO outperformed DINOv2 models pretrained on natural images in cell-line and protein-localisation classification [7]. As in the released Cell-DINO code, each channel of each tile has its own mean subtracted and is divided by its own standard deviation before entering these three models. Their released weights were loaded into the VisionTransformer class of timm, and the outputs matched those of the code released by the Cell-DINO authors exactly. For the vision transformers other than OpenPhenom, the embedding of a tile is the class token concatenated with the mean of the patch tokens. ResNet-50 is a convolutional network; its last layer gives a 7×7 grid of positions, each a 2048-dimensional vector, and the embedding of a tile is the mean of these 49 vectors. The embedding of a field is the mean of the embeddings of its tiles.

The three BBBC021 stains are presented to the natural-image models in two modes. In the colour mode, DNA, *β*-tubulin and F-actin are placed in the red, green and blue channels of one image, and the model embeds all three stains in one forward pass. In the per-channel mode, each stain is copied to all three input channels as a grey image and embedded separately; the three embeddings are then concatenated. The per-channel mode assigns no colour to any stain, but it needs three forward passes and gives an embedding three times as long. The channel-adaptive Cell-DINO model receives each stain as its single input channel, and the three 2048-dimensional embeddings are concatenated into one of 6,144 dimensions. The HPA model takes four channels in the order microtubules, protein, nucleus and endoplasmic reticulum; DNA is placed in the nucleus channel, *β*-tubulin in the microtubule channel, the other two channels are zero, and F-actin is not used. The Cell Painting model takes five channels in the order DNA, endoplasmic reticulum, RNA, actin with Golgi and plasma membrane, and mitochondria; DNA is placed in the first channel, F-actin in the fourth, and *β*-tubulin is not used. These channel assignments follow the channel order documented for each pretraining set. OpenPhenom is a masked autoencoder; it accepts images with different numbers and orders of channels [10], and its ViT-S/16 encoder was trained on RxRx3 and JUMP Cell Painting images [32]. OpenPhenom receives the three stains in one forward pass, as 8-bit tiles, as in the example that Recursion released with the model on Hugging Face [32]. Recursion’s code divides pixel values by 255 and then standardises each image and channel (instance normalisation). The embedding of a tile concatenates, for each stain, the mean of that stain’s patch tokens. A configuration is a combination of a model and a mode of presenting the stains. The seven natural-image models, each in two modes, give 14 configurations, and the four cell-specific models, each in one mode, give 4 more, 18 in total.

### 2.6. Profiles and evaluation

Field embeddings are averaged within each well to give the well profile, and the profile of a treatment is the mean of the profiles of its wells. Each component of a profile corresponds to one dimension of the embedding. All DMSO wells receive the same treatment, so under Assumption 4 a difference between the DMSO profiles of two plates is a batch effect. The normalisations below use the DMSO wells to estimate this difference and remove it from the profiles. Raw profiles, that is, profiles without normalisation, are compared with five normalisations.

The first, per-plate standardisation, subtracts the mean and divides by the standard deviation of the DMSO wells on the same plate, for each component. The second, per-plate typical variation normalisation (TVN), further whitens all profiles with the covariance matrix of the standardised DMSO wells, pooled over all plates. Whitening is the linear map that turns the covariance matrix of the DMSO wells into the identity matrix, so it down-weights the directions in which the DMSO wells vary most. Both are variants of the original TVN, and they are called per-plate because the standard deviation is estimated on each plate. In the original TVN, Ando et al. whitened with all control wells of the experiment [4].

In the first evaluation, the two per-plate normalisations lowered NSC accuracy relative to raw profiles in all 18 configurations (Table S2 of the supplementary note). The main cause is that the standard deviation of each of up to 6,144 components is estimated separately for each plate, from only the six DMSO wells of that plate. With only six values, the estimated standard deviation of many components is much smaller than the true value, so these components are amplified by the division (Section 3.5 measures the fraction of such components). The cosine similarity sums the products of corresponding components, so the amplified components dominate this sum, and the nearest neighbour is chosen mainly by them, although their amplification comes only from estimation error.

The next three normalisations were added to avoid this amplification of components. All three estimate only one quantity on each plate, the mean of its DMSO wells, and subtract this mean from every profile of the plate; a subtraction amplifies no component. The third, called mean subtraction, does only this subtraction and nothing else. The fourth, called mean subtraction with pooled standard deviation, then divides each component by the standard deviation of that component over all 330 DMSO wells of all plates. The fifth, called pooled TVN, then whitens all profiles with the covariance matrix of the 330 centred DMSO wells pooled over all plates. Of the five, pooled TVN is the closest to the original TVN. These three were defined before their own results were seen. They were motivated by the accuracy that the two per-plate normalisations lost on this test set, which is a limitation discussed in Section 4. There are fewer DMSO wells (330) than components (up to 6,144), so the covariance matrix has many zero eigenvalues and cannot be inverted. Every whitening therefore adds 0.01 times the mean eigenvalue to each eigenvalue before inversion. Specifically, with Σ = *U* Λ*U* ^⊤^ the covariance matrix of the centred DMSO profiles, each profile *x* is mapped to (Λ + *ϵI*)^−1*/*2^*U* ^⊤^*x*, with *ϵ* equal to 0.01 times the mean eigenvalue. Because of *ϵ*, the covariance matrix of the DMSO wells after this map is only close to the identity. In pooled TVN the DMSO profiles have been centred on each of the 55 plates, so the rank of Σ is at most 275. Table S2 of the supplementary note summarises all five normalisations; the tables of the Results show raw profiles and pooled TVN. The released result files contain all six. After the results above were known, two situations with fewer control wells were added as an exploratory analysis. In the first, each plate is centred on the mean of only *k* of its six DMSO wells (*k* = 1, 2 or 3, chosen at random, 20 draws for each *k*), with or without the whitening of pooled TVN estimated on the chosen wells. In the second, each plate is centred on all six DMSO wells, and the whitening is estimated on the DMSO wells of one batch only and applied to all plates; each of the ten batches serves once as this batch. Accuracy is averaged over the draws or over the ten batches. For the compound-level test of these averages, the difference of each compound defined below is summed over the draws or batches.

Each treatment is assigned the MoA class of its nearest neighbour under cosine similarity among the other treatments. Under the NSC rule the neighbour must be a different compound, so that a correct prediction comes from another compound with the same MoA and not from the same compound at another concentration. All 103 treatments are evaluated under this rule [1]. Under the NSCB rule, no batch that contains wells of the neighbour may also contain wells of the treatment being predicted. Following Ando et al. [4], the NSCB evaluation removes the cholesterol-lowering and kinase inhibitor classes, because each occurs in a single batch, so their treatments have no neighbour of the same class in another batch and are always predicted incorrectly. This leaves 92 treatments, so one treatment corresponds to 1.09 percentage points. Because NSC and NSCB are computed on different sets of treatments, the drop from NSC to NSCB is not due to the batch effect alone. Two configurations A and B are compared on the same treatments with the exact two-sided McNemar test. Treatments that both configurations predict correctly, or both incorrectly, say nothing about which configuration is better, so the test uses only the treatments on which the two configurations disagree. Let *a* be the number of treatments that A predicts correctly and B does not, and *b* the number that B predicts correctly and A does not. The result is written as “*a* against *b*” with the *p* value. For example, on the original set, fine-tuning with re-imaged tiles against fine-tuning with standard augmentations gives “7 against 0” under NSC (Section 3.1). That is, 7 treatments are predicted correctly only by the first and no treatment only by the second. The *p* value is the probability of a split at least as uneven as the observed one if the two configurations were equally accurate. A small *p* value therefore means that such a split would be unusual between two equally accurate configurations. When *p* is below 0.05, the difference is called statistically significant. For example, 7 against 0 gives *p* ≈0.016, whereas 2 against 0 gives *p* = 0.5. The test never gives *p* < 0.05 when the two configurations disagree on fewer than six treatments; with exactly six, all six must change in the same direction. The McNemar test treats the treatments as independent, although the 103 treatments belong to 38 compounds, each at one to seven concentrations. Each comparison is therefore repeated at the level of compounds. For each compound, the number of its treatments predicted correctly only by A minus the number predicted correctly only by B is computed, and an exact sign-flip test asks whether these differences favour one configuration. This test cannot give *p* < 0.05 when fewer than six compounds differ. A bootstrap that resamples compounds gives a 95% interval for the difference in accuracy.

To measure directly how much plate information remains in the embeddings, the plate and the batch of the 1,320 DMSO fields are predicted from their embeddings. The classifier is a logistic regression (penalty parameter *C* = 0.1) on the first 50 principal components of the embeddings, after each dimension is scaled to mean 0 and standard deviation 1. Accuracy is measured by five-fold cross-validation, and the scaling of each dimension and the principal component analysis are both refitted in each fold on the training part only. As a check, the plate is also predicted by two non-linear classifiers on the same 50 principal components, a support vector machine with an RBF kernel (*C* = 10) and a perceptron with one hidden layer of 256 units, and by logistic regression on 200 principal components. All measurements of plate information are computed on the same machine from the saved embeddings. When the plate is predicted, all fields of a well are held out together, because the four fields of a well are nearly identical; if they were split, the classifier would only need to recognise the well to predict the plate. When the batch is predicted, whole plates are held out, so that the classifier cannot recognise the plate and infer the batch from it. All DMSO wells receive the same treatment, so the accuracy above chance (1.8% for 55 plates and 10% for ten batches) measures plate information that the treatment does not explain.

Every evaluation consists of the three steps of Fig. 2d, image scaling, foundation model and profile, and uses one of two choices at each step. The default choices are percentile scaling, a frozen foundation model and raw profiles. The three corrections change the choice at exactly one step, namely correction (1) per-plate scaling (Section 2.3), correction (2) a fine-tuned foundation model (Section 2.7) and correction (3) pooled TVN. Correction (3) was tested on all 18 configurations. Correction (1) was tested on four models, that is, five configurations (DINOv2 ViT-B/14 in colour and per-channel mode, the channel-adaptive Cell-DINO model, Cell-DINO HPA and OpenPhenom), with and without the square root. Correction (2) was tested on the channel-adaptive Cell-DINO model. Corrections (1) and (2) were each evaluated on raw profiles and together with correction (3); correction (1) together with correction (2) was not tested. Table S1 of the supplementary note lists all combinations.

### 2.7. Fine-tuning with re-imaged tiles

The second group of parameters consists of noise, blur and crosstalk, together with the shot-noise level set by the photon budget. Removing these parameters from the images requires their values on every plate. Deblurring needs the point spread function *h*, unmixing the crosstalk needs the matrix *M*, and noise can only be estimated, not removed exactly. The BBBC021 dataset does not include measurements of *h, M* or the noise level for each plate, nor images of calibration samples to measure *h* or *M*, such as fluorescent beads or wells stained with a single dye. Measuring the gain on the BBBC021 images themselves, which is needed to know the shot-noise level, does not give consistent results either (Section 2.2). The re-imaging does not need these true values, because it can re-image a tile with many random parameter values within a plausible range, as in the randomisation of simulator parameters used to train models for real data [33]. Instead of removing these parameters from the images, the channel-adaptive Cell-DINO model is therefore fine-tuned so that its embeddings become less sensitive to them (Fig. 2b). A tile and its re-imaged copy contain the same cells and differ only in the imaging parameters that the re-imaging simulates, so an embedding that reflects only the cells should be nearly the same for both images. The fine-tuning increases the cosine similarity between the embedding of the re-imaged tile and the embedding of the original tile. The aim is that after fine-tuning, differences in noise, blur and crosstalk between plates change the embeddings less, so that the part of the batch effect caused by these parameters decreases. The fine-tuning loss is smallest when the two embeddings point in the same direction. At the highest noise levels, small morphological details of the cells have a smaller amplitude than the noise, so the re-imaged tile does not contain enough information to give exactly the embedding of the original tile, and the two embeddings cannot point in exactly the same direction. The main experiment uses the 4,608 tiles of the original set (Section 2.1).

The first re-imaging step converts the tile to photoelectron counts, so it needs the gain *g* and offset *b* of the camera when the tile was recorded. Both change between plates, so they are estimated separately for each JUMP plate, on eight DMSO fields of that plate, and used for every tile cut from the images of that plate. Each DMSO field is divided into blocks of 8×8 pixels. A block is much smaller than the 256×256 pixel tile that the model receives and serves only to estimate the gain; it must be small so that the signal within a background block is nearly constant. Each block gives two numbers, the mean and the variance of its 64 pixel values. In a flat background block the pixels differ only by noise. Let *µ* and *v* be the mean and variance of the pixels of the block, and *λ* the mean photoelectron count. By (1), *µ* = *gλ* + *b* and *v* = *g*^2^*λ* + *σ*^2^. Eliminating *λ* between these two equalities gives

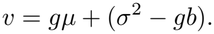

The points (*µ, v*) of all background blocks therefore lie on one straight line with slope *g*, the photon transfer curve (Section 2.2). In a block that lies on a cell, the pixels also differ because part of the block is a bright nucleus and the rest is dark background, so the variance is much larger and the point (*µ, v*) of the block lies above the line *v* = *gµ* + (*σ*^2^ − *gb*) of the background blocks; including such points would make the estimated slope too large. Blocks on cells are usually brighter than background blocks, so only the blocks whose mean is below the median are used. Among these blocks, only those with the lowest variance at each level of the mean are kept, to remove dark blocks that still touch the edge of a cell, and the gain is the slope of the line fitted to the kept blocks. The supplementary note describes the selection of blocks and the fit in detail. Foi et al. likewise estimate the noise only on smooth regions, away from edges and texture [11].

To test the gain estimation just described, three simulated images were generated with (1) from a scene with background, nucleus-like bright spots and uneven illumination, with gains of 0.8, 2 and 5. The estimation uses only the pixel values of the image, not the chosen gain, and gave 0.807, 1.94 and 5.19, that is, 0.9%, 3.2% and 3.8% away from the values used to generate the images. These deviations are small compared with the range of 0.5 to 2 times by which step 6 of the re-imaging, described below, changes the gain.

The estimates on the eight JUMP plates of the original set were as follows. The gain is a property of the camera, so every channel should give the same value. On plates with large background areas, all five channels gave 0.26 to 0.32 grey levels per photoelectron. On the other plates, the channels whose stain covers most of the field gave up to 0.9, because cell texture adds variance. The DNA channel, which has the largest background area, gave 0.26 to 0.28 on all eight plates, so the DNA value is used for every channel. The offset *b* is the grey level without light, so it is estimated from the darkest pixels, where there is almost no stain. For each channel and each DMSO field, the 0.1th percentile of the pixel values is taken, the value below which only 0.1% of the pixels lie, about 1,170 of 1,166,400. A percentile is used instead of the minimum so that a few noisy pixels do not decide the result. The offset of the channel on the plate is the median of the eight values from the eight fields.

A tile is re-imaged in six steps, following the order of image formation in Eq. (1). Step 1 converts the tile to photoelectrons, *N* = max(*I* − *b*, 0)*/g*; this value is a non-negative real number. Step 2 adds crosstalk between adjacent channels, with a fraction of up to 5%. Step 3 blurs with a Gaussian of standard deviation up to 2 pixels. Step 4 simulates uneven illumination, which Assumption 1 ignores (Section 2.2). The photoelectron count at each pixel is multiplied by an illumination field *F* = 1 + *a f*. Here *f* is a random quadratic surface in the pixel coordinates, with a tilt in both directions and a curvature, divided by the largest value of |*f*| over all pixels of the tile so that *f* lies in [−1, 1]. Then *a* is the largest deviation of the field, and *a* is drawn uniformly between 0 and 0.25. The brightness therefore varies smoothly over the tile, up to 25% above or below that at the tile centre. The same field is used for all five channels. Step 5 simulates a plate imaged with fewer photons. Each photoelectron is kept with a probability *q*, drawn once per tile log-uniformly between 0.003 and 1, so the mean *λ* at each pixel becomes *qλ* and the noise relative to the signal rises from 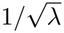 to 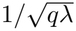, by a factor of up to about 18 for *q* = 0.003. Before sampling, the value at each pixel is rounded to the nearest non-negative integer, and the number of kept photoelectrons is drawn from a binomial distribution. JUMP tiles contain many photons, so for large *q* the tile hardly changes. The probability *q* is therefore drawn log-uniformly, so that every order of magnitude of *q* gets the same number of samples, instead of letting most samples fall at large *q*. Measured on 2,880 single-channel tiles of eight JUMP plates, with this step only, the median correlation between a tile and the original tile is 0.999 for *q* = 0.05. For *q* = 0.003 it is still 0.95 to 0.99 in the four brighter channels, but only 0.80 in the MitoTracker channel, the darkest one. The lower bound of 0.003 is therefore the level at which shot noise clearly changes the channel with the fewest photons. If before this step the photoelectron count at each pixel is Poisson distributed with mean *λ*, the count that remains after it is Poisson distributed with mean *qλ* (Proposition 1 of the supplementary note, verified in Lean). Its variance is therefore *qλ*, as for the shot noise of an image recorded with a smaller photon budget. Step 3 also smooths the shot noise already present in the original tile, so before step 5 the count is Poisson distributed only approximately; when most photoelectrons are discarded, the new shot noise is much larger than the old. Step 6 records the image with the gain multiplied by a factor between 0.5 and 2, an offset between 100 and 600 and read noise with a standard deviation between 2 and 15 grey levels. The recorded image is clipped to the range 0 to 65,535 and not rounded. The ranges of steps 2, 3, 4 and 6 were set once before training and were not tuned on the results. The offset does not change the input of the model, because the model standardises each tile; the lower bound of 100 grey levels only needs to be much larger than the read noise, here more than 6 times the largest standard deviation of 15 grey levels, so that almost no pixel is clipped at 0. The ranges of crosstalk, blur, uneven illumination, gain and read noise are not based on measurements of the BBBC021 plates, because these parameters cannot be measured on the BBBC021 images (Section 2.2). Steps 2, 3 and 5 only add crosstalk, add blur and remove photons relative to the original tile, because re-imaging cannot remove crosstalk, blur or noise already present in the tile. A re-imaged tile is therefore never sharper, lower in crosstalk or less affected by shot noise than the original tile. Brightness and contrast are not changed beyond what these steps imply, because the model standardises each tile, so a separate affine change would not alter its input (Section 2.4).

The channel-adaptive Cell-DINO model is a ViT-L/16 vision transformer with 24 Transformer blocks that takes one channel of the tile at a time (Fig. 2c). The single-channel tile is resized to 224×224 pixels, standardised by its own mean and standard deviation and divided into 196 patches of 16×16 pixels. In each block, multi-head attention uses two weight matrices, the qkv projection of size 3072×1024 and the output projection proj of size 1024×1024. The embedding of one channel is the class token concatenated with the mean of the 196 patch tokens, 2048 dimensions. The model has 302.8 million parameters. The supplementary note describes this architecture in detail.

Fine-tuning is an embedding distillation, of the same form as the asymmetric distillation of Alexis et al., in which a frozen teacher receives clean images and a student with the same initialisation receives distorted ones [21]. Here the distorted image is the tile re-imaged with the image formation model, and only the low-rank adapters are trained. The reference model is the model before fine-tuning, kept frozen; it computes the embedding of the original tile. A copy of the model with low-rank adapters (LoRA) [34] computes the embedding of the re-imaged tile, and the loss is one minus the cosine similarity of the two embeddings. The reference model must stay fixed. If both branches were trained, the model could give every tile the same embedding; the loss would then be zero, but the embedding would carry no information about morphology. The fixed embedding of the reference model rules out this solution, so the embedding of the fine-tuned model on a re-imaged tile has to stay close to the embedding of the original model on the original tile. The adapters are not a separate model but sit inside the foundation model, at the two projections qkv and proj of all 24 blocks (Fig. 2c). At each projection the weight *W* is kept and a low-rank matrix 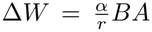 is added, with *r* = 8, *α* = 16, *A* of size 8×1024 and *B* of size *d*× 8, where *d* = 3072 for qkv and *d* = 1024 for proj. Here *r* is the rank of Δ*W*, and *α/r* scales the adapter branch. Hu et al. note that, when optimising with Adam, tuning *α* is roughly the same as tuning the learning rate [34]; here *α* = 16 = 2*r*, and both *α* and the learning rate were set once before training and not tuned. Only *A* and *B* are trained, 1.18 million parameters in total, and *B* starts at zero, so training starts exactly from the model before fine-tuning. After training, Δ*W* is merged into *W*, so the fine-tuned model has the same architecture and is used in the same way as the foundation model, with different weights. Fine-tuning all weights can distort pretrained features and reduce accuracy under distribution shift [35]. Low-rank adaptation keeps these weights fixed and trains only the adapters [34].

The control uses the same JUMP tiles, the same loss and the same training, and only replaces the re-imaged tile with the JUMP tile after per-channel standard augmentations. In both pipelines each single-channel tile is scaled between its own 1st and 99.9th percentiles to the interval [0, 1], then resized and standardised as above. A re-imaged tile is scaled after the six re-imaging steps. In the control, the tile is scaled first and then augmented. The augmentations are multiplication by a factor between 0.6 and 1.4, addition of an amount between −0.3 and 0.3, clipping to [0, 1], raising to a power gamma between 0.7 and 1.4, Gaussian blur with standard deviation between 0.1 and 2 pixels with probability 1/2, and solarisation, which replaces every value above 0.5 by one minus that value, with probability 1/5. The multiplication and addition by themselves are removed by the standardisation of each tile, so only the values clipped out of [0, 1] change the input of the model. To increase the variety of the training data, each pair of tiles, an original tile and its re-imaged or augmented copy, is rotated at random by 0, 90, 180 or 270 degrees and mirrored with probability 1/2. Both tiles receive the same rotation and mirroring, so that they still show the same cells in the same orientation and differ only by the re-imaging or by the standard augmentations. Training runs for 1,500 steps, each with 24 single-channel tiles, using AdamW without weight decay and a learning rate of 2×10^−4^. The reference model runs in inference mode without gradients, and both models run in mixed precision with float16. The learning rate rises linearly over the first 5% of the steps and then decays with a cosine schedule. Each training run takes 25 to 38 minutes on one T4 GPU. The validation set consists of 5% of the tiles of the original set, held out from training. The loss on the validation set is only monitored during training. The model that is evaluated is the model at the last step, not one selected on the validation set. Each variant is trained three times, with random seeds 0, 1 and 2 for the adapter initialisation, the sampling order and the re-imaging; the choice of tiles and of the validation set uses seed 0 throughout. The sampler of the main experiment also mixes the machine time into its seed, so the three runs cannot be repeated step by step. The three training runs use the same JUMP tiles and the same validation split, and differ only in the initialisation of the adapters, the sampling order and the random values of the re-imaging or of the standard augmentations. The fine-tuned models are evaluated on BBBC021 in exactly the same way as the frozen model. Each stain is embedded separately after percentile scaling, and plate information is measured in the same way.

A second experiment tests whether the results depend on the size and diversity of the training set. It uses exactly the fine-tuning method above, with the same loss, adapters, re-imaging and training settings; only the construction of the validation sets changes, in two respects. First, the validation set consists of all tiles of 5% of the fields, and no tile of these fields is used for training. In the main experiment the validation set consists of 5% of the tiles, so two tiles cut from the same field, which may overlap and contain the same cells, can fall into different sets. Second, the 288 tiles of plate BR00117011, which is not used for training, form a second validation set. Both validation sets are only monitored, as in the main experiment. The re-imaging pipeline is trained once on each set described in Section 2.1, the original, double, triple and 23-plate sets. The control pipeline with standard augmentations is also trained once on the original set and once on the 23-plate set. For every set the number of training steps is kept at 1,500, so the model always sees 36,000 single-channel tiles and differences between the sets come from the size and diversity of the training set, not from the number of model updates. In the three larger sets each tile is therefore used fewer times than in the original set.

Six additional training variants test which part of the re-imaging pipeline produces the difference from the control pipeline. All six use the original set, the validation split of the second experiment and the same training parameters. The first variant is the control pipeline with one more scaling. In the re-imaging pipeline, the percentile scaling is the last step before the tile is resized and standardised, whereas in the control pipeline the tile is scaled before the standard augmentations. To remove this difference in order, the tile after the standard augmentations is scaled once more by its own 1st and 99.9th percentiles, so that the scaling is the last step in both pipelines. This variant, called standard augmentations with scaling last, is trained three times, with seeds 0, 1 and 2. The other five variants are the re-imaging pipeline with only one part of the re-imaging kept, namely fewer photons only (step 5), blur only (step 3), crosstalk only (step 2), uneven illumination only (step 4) and the camera step only (step 6, that is, gain, offset and read noise). In each variant the remaining steps are switched off, that is, no crosstalk is added, no blur is applied, the illumination field is flat, every photoelectron is kept, and the image is recorded with the gain unchanged, no offset added and no read noise added. Each of these five variants is trained once, with seed 0. The six additional variants were added after the main results were known.

### 2.8. Evaluation on the CPJUMP1 test plates

The CPJUMP1 test plates (Section 2.1) are used to test whether the difference between the fine-tuned model and the frozen model on BBBC021 also appears on a second set of images. Three models are compared, the frozen channel-adaptive Cell-DINO model, the model fine-tuned with re-imaged tiles and the model fine-tuned with standard augmentations. The two fine-tuned models were trained once more on the original set, with seed 0 and the validation split of the second experiment in Section 2.7. This analysis was added after the results on BBBC021 were known. The list of plates, the labels and the normalisations were fixed before any accuracy was computed on these plates.

Two fields of view are used from each well, at the 1st and the 5th of the 9 or 16 imaging positions of the well. Each channel of a field is scaled by its own 1st and 99.9th percentiles. The field of 1080×1080 pixels is cut into 16 non-overlapping tiles of 256×256 pixels, the tiles that contain only background are dropped by the rule of Section 2.5, and the remaining tiles are resized to 224×224 pixels. Each of the five channels is embedded separately, and the five 2048-dimensional embeddings are concatenated into one vector of 10,240 dimensions. The embedding of a field is the mean of the embeddings of its tiles, and the profile of a well is the mean of the embeddings of its two fields.

Each group of plates is analysed separately, because the cell line and the treatment time differ between the groups. Within a group, the profile of a compound is the mean of the profiles of its wells over all plates of the group. For each compound, the nearest neighbour by cosine similarity is sought among the other compounds, as in the NSC rule on BBBC021, and the prediction is correct if the neighbour carries the same label. There are two kinds of label. The first is the MoA in the annotation table of the Drug Repurposing Hub, in which each compound was annotated with its mechanism of action and protein targets from public databases and manual curation of the literature [36, 37]. A compound is used if this table gives exactly one MoA for it and at least one other compound has the same MoA, which leaves 120 compounds in 48 MoAs. With a neighbour chosen at random, the expected accuracy is 1.5%. The second is the gene target in the annotation table of CPJUMP1 [22]. This table gives a gene target for 260 compounds, and each of the 130 gene targets has exactly two compounds, so the expected accuracy with a random neighbour is 0.4%. A third evaluation, finding the well of the same compound on another plate of the group, is not reported, because all three models were correct for every well and this evaluation therefore cannot tell the models apart. The plates share one plate layout, so the position of a well may also help to recognise the well of the same compound.

Profiles are evaluated raw and after two normalisations of Section 2.6, computed separately within each group of plates. In pooled TVN, the mean of the 64 DMSO wells of a plate is subtracted from every profile of that plate, and all profiles are then whitened with the covariance matrix of the DMSO wells of all plates of the group. In the centring on few wells, each plate is centred on only *k* DMSO wells chosen at random (*k* = 1, 2 or 3, 20 draws for each *k*), without whitening, and accuracy is averaged over the draws. Two models are compared at the level of compounds with the exact sign-flip test (Section 2.6); with several draws of wells, the difference of each compound is summed over the draws.

## 3. RESULTS

Section 3.1 presents the main result. The channel-adaptive Cell-DINO model fine-tuned with re-imaged tiles is compared with the same model before fine-tuning and after fine-tuning with standard augmentations (Tables 1, 2 and 3). Section 3.2 compares these three models on the CPJUMP1 test plates (Table 4). Section 3.3 then presents the effect of per-plate intensity scaling, a correction that acts on the images instead of the model (Table 5). Next, Section 3.4 measures the plate information left in the embeddings after these two corrections (Table 6). Finally, Section 3.5 compares 18 frozen model configurations, that is, models without fine-tuning, on raw profiles and after the profile normalisations against the DMSO wells (Table 7).

**Table 1.** Fine-tuning of the channel-adaptive Cell-DINO model on CPJUMP1 tiles, evaluated on BBBC021 with percentile-scaled input (percent). Fine-tuned values are means over three training runs with the range in parentheses. The experiment on the size and diversity of the training set is in Table 2.

|  | Raw |  | Pooled TVN |  |
| Model | NSC | NSCB | NSC | NSCB |
|---|---|---|---|---|
| Frozen | 81.6 | 67.4 | 97.1 | 92.4 |
| Fine-tuned, standard aug. | 83.5 | 69.9 | 98.1 | 94.2 |
|  | (83.5–83.5) | (69.6–70.7) | (98.1–98.1) | (93.5–94.6) |
| Fine-tuned, **re-imaging** | **90.6** | **72.8** | 98.1 | 94.6 |
|  | (90.3–91.3) | (72.8–72.8) | (98.1–98.1) | (94.6–94.6) |

**Table 2.**
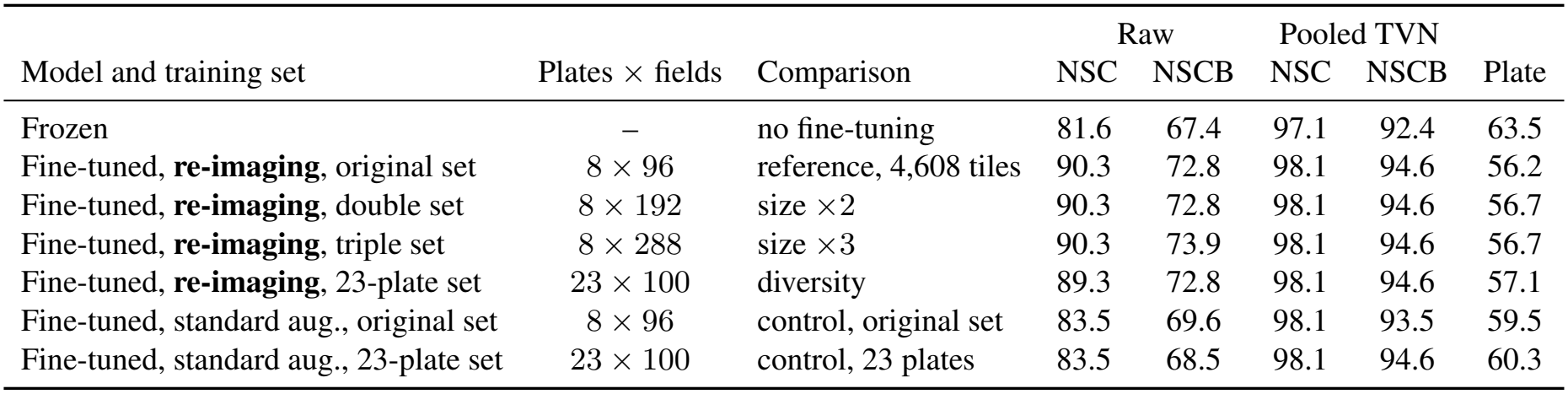
Size and diversity of the training set when the channel-adaptive Cell-DINO model is fine-tuned, evaluated on BBBC021 with percentile-scaled input (percent). Each row is one training run; the plates×fields column gives the number of plates times the number of fields per plate (Section 2.1). The comparison column states what the row tests. The double and triple sets use the same eight plates as the original set and differ only in size; the 23-plate set has nearly as many tiles as the triple set and differs from it only in diversity. The plate column is the plate accuracy from the DMSO embeddings.

**Table 3.** Six additional training variants on the original set, evaluated on BBBC021 with percentile-scaled input (percent). The row with scaling last is the mean of three training runs, with the range in parentheses; every other row is one training run. The last column is the validation loss before fine-tuning, that is, 1 minus the cosine similarity between the embeddings of the modified tile and of the original tile, both from the frozen model.

|  | Raw |  | Pooled TVN |  | Initial |
| Training variant | NSC | NSCB | NSC | NSCB | loss |
|---|---|---|---|---|---|
| Frozen | 81.6 | 67.4 | 97.1 | 92.4 | – |
| Re-imaging, all six steps | 90.3 | 72.8 | 98.1 | 94.6 | 0.48 |
| Standard augmentations | 83.5 | 69.6 | 98.1 | 93.5 | 0.39 |
| Standard augmentations, scaling last | 83.5 | 69.6 | 98.1 | 93.8 | 0.38 |
|  | (83.5–83.5) | (68.5–70.7) | (98.1–98.1) | (93.5–94.6) | (0.37–0.40) |
| Fewer photons only (step 5) | 85.4 | 68.5 | 98.1 | 92.4 | 0.25 |
| Blur only (step 3) | 81.6 | 67.4 | 96.1 | 92.4 | 0.21 |
| Crosstalk only (step 2) | 81.6 | 67.4 | 97.1 | 92.4 | 0.007 |
| Uneven illumination only (step 4) | 81.6 | 67.4 | 98.1 | 94.6 | 0.004 |
| Camera only (step 6) | 81.6 | 66.3 | 98.1 | 92.4 | 0.004 |

**Table 4.** Accuracy of predicting the label of a compound from its nearest neighbour on the nine CPJUMP1 test plates, by group of plates (percent). An MoA label is available for 120 compounds and a gene target label for 260 compounds; a neighbour chosen at random gives expected accuracies of 1.5% and 0.4%. The two fine-tuned models were trained once on the original set. The centred rows are means over 20 draws of DMSO wells, without whitening (Section 2.8).

|  |  | MoA |  |  | Gene target |  |  |
| Group of plates | Profiles | Frozen | Standard augmentations | **Re-imaging** | Frozen | Standard augmentations | **Re-imaging** |
|---|---|---|---|---|---|---|---|
| A549, 48 h | raw | 15.8 | 16.7 | 16.7 | 4.2 | 3.5 | 3.8 |
|  | pooled TVN | 15.8 | 15.8 | 17.5 | 6.5 | 5.4 | 5.8 |
|  | centred on 1 well | 13.8 | 12.5 | 14.9 | 4.0 | 4.0 | 4.3 |
|  | centred on 2 wells | 13.6 | 12.7 | 14.5 | 4.0 | 3.9 | 4.2 |
|  | centred on 3 wells | 13.0 | 12.2 | 14.2 | 4.0 | 3.9 | 4.3 |
| U2OS, 24 h | raw | 7.5 | 5.8 | 5.8 | 2.7 | 2.7 | 2.7 |
|  | pooled TVN | 6.7 | 6.7 | 8.3 | 3.8 | 3.8 | 2.7 |
|  | centred on 1 well | 5.5 | 5.7 | 5.4 | 2.7 | 3.1 | 2.5 |
|  | centred on 2 wells | 5.3 | 5.8 | 5.3 | 2.8 | 3.3 | 2.3 |
|  | centred on 3 wells | 5.4 | 5.8 | 5.2 | 2.7 | 3.1 | 2.3 |
| U2OS, 48 h | raw | 3.3 | 1.7 | 5.0 | 1.9 | 1.9 | 2.3 |
|  | pooled TVN | 7.5 | 6.7 | 7.5 | 3.1 | 3.1 | 3.1 |
|  | centred on 1 well | 2.8 | 0.7 | 3.4 | 2.2 | 2.2 | 2.5 |
|  | centred on 2 wells | 2.8 | 0.8 | 3.2 | 2.0 | 1.9 | 2.2 |
|  | centred on 3 wells | 2.7 | 0.8 | 3.3 | 1.9 | 2.0 | 2.2 |

**Table 5.** Effect of the per-plate scaling of Section 2.3 on accuracy (percent). Percentile is percentile scaling, plate is the scaling 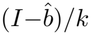, and plate, sqrt is the square root of 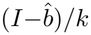.

|  |  | Raw |  | Pooled TVN |  |
| Configuration | Scaling | NSC | NSCB | NSC | NSCB |
|---|---|---|---|---|---|
| DINOv2 B/14 colour | percentile | 94.2 | 78.3 | 94.2 | 89.1 |
|  | plate | 90.3 | 69.6 | 92.2 | 87.0 |
|  | plate, sqrt | 94.2 | 76.1 | 96.1 | 89.1 |
| DINOv2 B/14 per-ch. | percentile | 96.1 | 85.9 | 95.1 | 91.3 |
|  | plate | 94.2 | 85.9 | 97.1 | 93.5 |
|  | plate, sqrt | 96.1 | 87.0 | 95.1 | 91.3 |
| Cell-DINO CA | percentile | 81.6 | 67.4 | 97.1 | 92.4 |
|  | plate | 81.6 | 67.4 | 98.1 | 93.5 |
|  | plate, sqrt | 81.6 | 58.7 | 96.1 | 88.0 |
| Cell-DINO HPA | percentile | 82.5 | 64.1 | 96.1 | 89.1 |
|  | plate | 82.5 | 65.2 | 94.2 | 87.0 |
|  | plate, sqrt | 73.8 | 50.0 | 90.3 | 80.4 |
| OpenPhenom | percentile | 60.2 | 52.2 | 85.4 | 76.1 |
|  | plate | 62.1 | 53.3 | 84.5 | 79.3 |
|  | plate, sqrt | 60.2 | 43.5 | 79.6 | 66.3 |

**Table 6.** Plate information in the embeddings of the 1,320 DMSO fields, measured as the cross-validated accuracy (percent) of a linear classifier that predicts the plate of held-out wells and the batch of held-out plates (chance 10). The lower block compares the frozen channel-adaptive Cell-DINO model with the two fine-tuned versions, means over three training runs.

| Configuration | Scaling | Plate | Batch |
|---|---|---|---|
| DINOv2 B/14 colour | percentile | 38.0 | 70.5 |
|  | plate | 42.5 | 71.1 |
|  | plate, sqrt | 41.1 | 72.9 |
| DINOv2 B/14 per-ch. | percentile | 50.6 | 81.1 |
|  | plate | 61.3 | 83.8 |
|  | plate, sqrt | 56.0 | 83.0 |
| Cell-DINO CA | percentile | 63.5 | 86.1 |
|  | plate | 63.3 | 86.9 |
|  | plate, sqrt | 68.6 | 89.6 |
| Cell-DINO HPA | percentile | 48.5 | 75.2 |
|  | plate | 49.4 | 75.8 |
|  | plate, sqrt | 51.8 | 75.2 |
| OpenPhenom | percentile | 50.1 | 82.6 |
|  | plate | 51.2 | 84.1 |
|  | plate, sqrt | 54.1 | 81.6 |
| *Cell-DINO CA, percentile scaling* |  |  |  |
| Frozen |  | 63.5 | 86.1 |
| Fine-tuned, standard aug. |  | 59.8 | 86.4 |
| Fine-tuned, **re-imaging** |  | **57.1** | 86.9 |

**Table 7.** MoA nearest-neighbour accuracy (percent) on BBBC021 with percentile-scaled inputs, for raw profiles and after pooled TVN. Dim is the embedding dimension. NSC uses 103 treatments and NSCB 92.

|  |  |  | Raw |  | Pooled TVN |  |
| Backbone | Input | Dim | NSC | NSCB | NSC | NSCB |
|---|---|---|---|---|---|---|
| ResNet-50 | colour | 2048 | 89.3 | 67.4 | 92.2 | 85.9 |
|  | per-ch. | 6144 | 91.3 | 76.1 | 97.1 | 92.4 |
| DINOv2 S/14 | colour | 768 | 90.3 | 72.8 | 97.1 | 91.3 |
|  | per-ch. | 2304 | 96.1 | 81.5 | 94.2 | 91.3 |
| DINOv2 B/14 | colour | 1536 | 94.2 | 78.3 | 94.2 | 89.1 |
|  | per-ch. | 4608 | 96.1 | 85.9 | 95.1 | 91.3 |
| DINOv2 L/14 | colour | 2048 | 91.3 | 73.9 | 95.1 | 88.0 |
|  | per-ch. | 6144 | 95.1 | 85.9 | 95.1 | 91.3 |
| DINOv3 S/16 | colour | 768 | 91.3 | 76.1 | 96.1 | 90.2 |
|  | per-ch. | 2304 | 95.1 | 85.9 | 94.2 | 91.3 |
| DINOv3 B/16 | colour | 1536 | 92.2 | 73.9 | 96.1 | 92.4 |
|  | per-ch. | 4608 | 95.1 | 85.9 | 95.1 | 92.4 |
| DINOv3 L/16 | colour | 2048 | 95.1 | 80.4 | 97.1 | 93.5 |
|  | per-ch. | 6144 | 96.1 | 87.0 | 97.1 | 92.4 |
| Cell-DINO CA L/16 | per-ch. | 6144 | 81.6 | 67.4 | 97.1 | 92.4 |
| Cell-DINO HPA L/16 | native | 2048 | 82.5 | 64.1 | 96.1 | 89.1 |
| Cell-DINO CP S/8 | native | 768 | 68.0 | 59.8 | 82.5 | 72.8 |
| OpenPhenom S/16 | native | 1152 | 60.2 | 52.2 | 85.4 | 76.1 |

### 3.1. Fine-tuning with re-imaged tiles

Table 1 shows the results of the channel-adaptive Cell-DINO model after fine-tuning. The validation tiles are the 5% of JUMP tiles held out from training (Section 2.7). Before fine-tuning, the embedding of a re-imaged validation tile had a mean cosine similarity of 0.50 to 0.52 with the embedding of the same tile without re-imaging, both computed by the frozen model. After fine-tuning, the cosine similarity between the embedding of the re-imaged tile from the fine-tuned model and the embedding of the tile without re-imaging from the frozen model was 0.91 to 0.92 in the three training runs. On raw profiles, fine-tuning with re-imaged tiles raised NSC accuracy from 81.6% to 90.3%, 90.3% and 91.3% in the three training runs. Fine-tuning with standard augmentations reached 83.5% in all three runs (2 against 0, *p* = 0.5). Fine-tuning with re-imaged tiles was more accurate than fine-tuning with standard augmentations in all three runs (7, 7 and 8 against 0, *p* ≤ 0.016). The 9 or 10 treatments that it corrected relative to the frozen model belong to three or four compounds. Six are the six concentrations of the Aurora kinase inhibitor AZ-A, two are nocodazole and one is mitomycin C, and the third run adds one camptothecin treatment. At the level of compounds the gain is therefore not significant, against the frozen model or against standard augmentations (*p* = 0.25, 0.25 and 0.125 in the three runs). The 95% interval of the gain over the frozen model from the bootstrap over compounds is 0.0 to 21 points in two runs and 1.0 to 22.5 points in the third. Under NSCB, fine-tuning with re-imaged tiles raised raw accuracy from 67.4% to 72.8% in all three runs (5 against 0, *p* = 0.062), and fine-tuning with standard augmentations reached 69.6% to 70.7%. On raw profiles the fine-tuned model remained less accurate than the frozen DINOv3 ViT-L/16 per channel (96.1% under NSC and 87.0% under NSCB, Table 7). Under NSCB the difference was significant over treatments in all three training runs (0 against 13, *p* < 0.001), with the 13 treatments from five compounds (*p* = 0.06 at the level of compounds); under NSC it was not (*p* between 0.07 and 0.13).

After pooled TVN, both fine-tuning variants reached 98.1% under NSC and 93.5% to 94.6% under NSCB. The NSCB accuracy of 94.6% is the highest in this study. After pooled TVN, however, neither variant differed significantly from the frozen model. Under NSCB, for example, the model fine-tuned with re-imaged tiles was right on two more treatments and wrong on none more (*p* = 0.5). The two variants did not differ significantly from each other either. The treatments that fine-tuning corrected on raw profiles were almost all among those that pooled TVN corrected for the frozen model. Under NSC, 27 of the 28 treatments corrected by fine-tuning in the three training runs were also corrected by pooled TVN; under NSCB, all 15 were. After pooled TVN, the frozen model was wrong on only 3 treatments under NSC and 7 under NSCB. On BBBC021, fine-tuning therefore improved raw profiles but showed no significant benefit once the profiles were normalised against the control wells. Relative to the frozen model, fine-tuning with re-imaged tiles also lowered the plate accuracy of the embeddings, but not their batch accuracy (Section 3.4).

With fewer control wells (Section 2.6), fine-tuning with re-imaged tiles kept a gain. When each plate was centred on one, two or three of its DMSO wells without whitening, the mean NSC accuracy over 20 draws rose from 76.4% to between 80.3% and 80.6%, from 80.7% to between 85.1% and 85.3%, and from 81.7% to between 86.1% and 86.2% in the three training runs. All nine gains were significant at the level of compounds (*p* ≤ 0.006, *p* ≤ 0.011 and *p* ≤ 0.025 for one, two and three wells), with 10 to 20 compounds favouring the fine-tuned model and 3 to 6 the frozen model. Fine-tuning with standard augmentations stayed within one point of the frozen model. Under NSCB the gain was significant at the level of compounds only with two wells (*p* between 0.02 and 0.05). When the two or three wells were also used for the whitening, the fine-tuned and frozen models no longer differed significantly. When the whitening was estimated on the DMSO wells of a single batch, the mean NSC accuracy over the ten batches rose from 90.1% to between 93.8% and 94.0%, a gain that was significant at the level of compounds against fine-tuning with standard augmentations (*p* ≤ 0.03) but not against the frozen model (*p* = 0.10 to 0.11). All values are in the released file `results/limited_controls_families.csv`.

Matched by name, five of the 38 labelled BBBC021 compounds (anisomycin, colchicine, epothilone B, PP-2 and simvastatin) also occur on the JUMP plates used for fine-tuning, so part of the gain could come from the model having seen images of these compounds. The fine-tuning uses neither labels nor compound identities. When these five compounds were excluded from the evaluation, raw NSC accuracy still rose from 82.6% to between 92.4% and 93.5% (9 to 10 against 0, *p* ≤ 0.004).

To test whether this gain depends on the size or the diversity of the training set, the re-imaging pipeline was retrained on three larger sets (Section 2.1); Table 2 gives all results. Retrained on the original set with the new validation sets, the model was right and wrong on the same treatments as in the first training run of the main experiment, under NSC and NSCB, on raw profiles and after pooled TVN. The double and triple sets, with the same eight plates but more tiles, kept raw NSC accuracy at 90.3%. The 23-plate set, with nearly as many tiles as the triple set but from more plates, gave 89.3%, one treatment fewer than the original set (*p* = 1). On each set the model was right on 8 or 9 more treatments under NSC than the frozen model and wrong on none more (*p* ≤ 0.008). Fine-tuning with standard augmentations did not improve with more data either. It reached 83.5% under NSC on both the original and the 23-plate set, and fine-tuning with re-imaged tiles was right on 7 more treatments than the control on the original set (*p* = 0.016) and 6 more on the 23-plate set (*p* = 0.031), and wrong on none more. The gain was therefore also observed with the 23-plate set. With the number of training steps fixed and one training run per set, a larger or more diverse training set gave no consistent further gain. After pooled TVN, every model of this experiment reached 98.1% under NSC and 93.5% to 94.6% under NSCB. At the end of training, the cosine similarity between the embedding of a re-imaged tile from the fine-tuned model and the embedding of the tile without re-imaging from the frozen model was 0.90 to 0.91 on the held-out fields and about 0.89 on plate BR00117011, which was not used for training. Before fine-tuning, with both embeddings from the frozen model, it was about 0.5. The cosine similarity on the plate not used for training was therefore only 0.01 to 0.02 below that on the training plates.

Six additional training variants (Section 2.7) test which part of the re-imaging pipeline is tied to the gain on raw profiles (Table 3). The comparisons in this paragraph and the next use the model fine-tuned with re-imaged tiles on the original set in Table 2, which reached 90.3% under NSC. When the control pipeline scaled the tile after the standard augmentations, NSC accuracy on raw profiles was 83.5% in all three training runs. Under NSC these three models were right and wrong on the same treatments as the model of the initial control pipeline on the original set. Compared with each of these three models, the model fine-tuned with re-imaged tiles was right on 7 more treatments and wrong on none more (*p* = 0.016); these 7 treatments belong to three compounds (*p* = 0.25 at the level of compounds). The difference between the re-imaging pipeline and the control pipeline therefore does not come from the order of the percentile scaling.

No single re-imaging step reproduced the gain of all six steps. With fewer photons only, NSC accuracy on raw profiles was 85.4%. This model was right on 4 more treatments, from four compounds, than the frozen model (4 against 0, *p* = 0.125), and was right on 5 fewer treatments than the model fine-tuned with all six steps (1 against 6, *p* = 0.125). Neither difference is significant. With blur only, crosstalk only or uneven illumination only, the fine-tuned model was right and wrong on the same treatments as the frozen model on raw profiles, under both NSC and NSCB. With the camera step only, NSC accuracy equalled that of the frozen model (1 against 1), and NSCB accuracy was one treatment below that of the frozen model. Each of these four models was right on 9 fewer treatments under NSC than the model fine-tuned with all six steps (0 against 9, *p* = 0.004; at the level of compounds *p* between 0.125 and 0.25). Before fine-tuning, the validation loss measures how much a transformation changes the embedding of the frozen model. This value was 0.48 with all six steps, 0.25 with fewer photons only and 0.21 with blur only, but only 0.004 to 0.007 with crosstalk only, uneven illumination only or the camera step only. For the gain and the offset, this small value agrees with Section 2.4, because the model standardises each tile and these two parameters therefore hardly change its input. Blur changed the embedding of the frozen model almost as much as fewer photons did, but fine-tuning with the blur step only did not raise accuracy relative to the frozen model. After pooled TVN, every additional training variant was within two treatments of the frozen model. Each single-step variant was trained once, and combinations of two to five steps were not tested.

### 3.2. CPJUMP1 test plates

Table 4 shows the accuracy of the three models on the CPJUMP1 test plates (Section 2.8). The accuracy of all three models was far lower than on BBBC021. For the MoA label, the highest value was 17.5%, that is, 21 of 120 compounds, in the group of A549 cells treated for 48 hours after pooled TVN, and in the two U2OS groups no model exceeded 8.3%. For the gene target label, no model exceeded 6.5%.

The model fine-tuned with re-imaged tiles did not differ significantly from the frozen model in any group of plates, for either label or under any normalisation (*p* ≥ 0.21 at the level of compounds). On raw profiles, for the MoA label, the number of compounds that only the model fine-tuned with re-imaged tiles predicted correctly against the number that only the frozen model predicted correctly was 2 against 1 in the group of A549 cells treated for 48 hours, 0 against 2 in the group of U2OS cells treated for 24 hours and 2 against 0 in the group of U2OS cells treated for 48 hours. After pooled TVN these counts were 2 against 0, 2 against 0 and 1 against 1. When each plate was centred on only one to three DMSO wells, the mean MoA accuracy of the model fine-tuned with re-imaged tiles was about 1 point above that of the frozen model in the group of A549 cells treated for 48 hours and about 0.5 points above it in the group of U2OS cells treated for 48 hours, and within 0.2 points of the frozen model in the group of U2OS cells treated for 24 hours. None of these differences is significant at the level of compounds (*p* ≥ 0.38). The gain of 3.9 to 4.6 points over the frozen model on BBBC021 in the same setting (Section 3.1) was therefore not reproduced on these plates.

Compared with the model fine-tuned with standard augmentations, the results of the model fine-tuned with re-imaged tiles were not consistent across the groups of plates. In the group of A549 cells treated for 48 hours, when each plate was centred on one, two or three DMSO wells, the model fine-tuned with re-imaged tiles was more accurate for the MoA label (*p* = 0.004, 0.033 and 0.031 at the level of compounds). In the group of U2OS cells treated for 24 hours, when each plate was centred on two DMSO wells, the model fine-tuned with standard augmentations was more accurate for the gene target label (*p* = 0.005). Table 4 corresponds to 90 comparisons of two models at the level of compounds, and five of them gave *p* < 0.05. In the fifth, the frozen model was more accurate than the model fine-tuned with standard augmentations for the MoA label, in the group of U2OS cells treated for 48 hours with two DMSO wells (*p* = 0.039). These *p* values are not corrected for the number of comparisons. On the CPJUMP1 test plates, fine-tuning with re-imaged tiles therefore neither raised nor lowered accuracy significantly relative to the frozen model. Each model predicted the MoA of at most 21 of 120 compounds correctly, so this comparison can detect only large differences between two models. All values are in the released files `results/jump_test_accuracy.csv` and `results/jump_test_pairs.csv`.

### 3.3. Per-plate intensity scaling

Table 5 and Fig. 3 show the effect of the per-plate scaling. For DINOv2 ViT-B/14 per channel, neither the per-plate scaling nor its square-root variant changed accuracy significantly relative to percentile scaling, with or without pooled TVN (*p* ≥ 0.5). The per-plate scaling with pooled TVN gave 97.1% under NSC and 93.5% under NSCB; against percentile scaling, 2 treatments were gained and none lost under each rule. In the colour mode, on raw profiles, the per-plate scaling lowered NSCB accuracy from 78.3% to 69.6% (0 against 8, *p* = 0.008). The square-root variant did not cause this loss (76.1%, *p* = 0.63). The DINOv2 ViT-B/14 embeddings changed little under per-plate scaling; their median cosine similarity to the percentile-scaled embeddings was 0.990 per channel and 0.987 in colour, against 0.85 and 0.88 between randomly paired fields.

For the two Cell-DINO models tested, the channel-adaptive and the HPA model, the per-plate scaling left the embeddings almost unchanged, as Section 2.4 explains. The median cosine similarity between the embedding of a field under per-plate scaling and under percentile scaling was 0.999 for the channel-adaptive Cell-DINO model and 1.000 for the HPA model (5th percentiles 0.989 and 0.992). For comparison, the median between the embeddings of two randomly paired fields was 0.65 and 0.84. Accuracy changed by at most two treatments under either rule (*p* ≥ 0.5). The square-root variant is not affine. With this variant, the embedding of a field was no closer to its own percentile-scaled embedding than the embeddings of two random fields are to each other (median cosine similarity 0.62 and 0.82), and accuracy fell. On raw profiles, NSCB accuracy fell from 67.4% to 58.7% for the channel-adaptive Cell-DINO model (0 against 8, *p* = 0.008) and from 64.1% to 50.0% for the HPA model (3 against 16, *p* = 0.004). After pooled TVN, the HPA model with the square root remained less accurate than with percentile scaling under both rules (*p* ≤ 0.031). Among the frozen models, the highest NSC accuracy, 98.1%, was reached by the channel-adaptive Cell-DINO model with per-plate scaling and pooled TVN; this configuration reached 93.5% under NSCB, equal to the highest NSCB accuracy of the frozen models, and did not differ significantly from percentile scaling (1 against 0 under each rule).

For OpenPhenom, per-plate scaling also hardly changed the embeddings. Under per-plate scaling, the median cosine similarity to the percentile-scaled embeddings was 0.9995 (5th percentile 0.997), against 0.89 between randomly paired fields, and accuracy did not change significantly (*p* ≥ 0.25). The square root changed the embeddings (median cosine similarity 0.86 to the percentile-scaled embeddings). After pooled TVN, the square root lowered NSCB accuracy from 76.1% to 66.3% (2 against 11, *p* = 0.022).

### 3.4. Plate information in the embeddings

Table 6 measures plate information directly. The lower the plate accuracy, the less plate information the embeddings carry; uniform random guessing among the 55 plates gives an expected accuracy of about 1.8%. From the DMSO embeddings, the classifier identified the plate in 50.6% of the fields of held-out wells for DINOv2 ViT-B/14 per channel and in 63.5% for the channel-adaptive Cell-DINO model. It identified the batch in 81.1% and 86.1% of the fields of held-out plates, against 10% by chance. For DINOv2 ViT-B/14, the per-channel mode improved NSCB accuracy but carried more plate information than the colour mode. Per-plate scaling did not reduce plate information for any configuration, except by 0.2 points for the channel-adaptive Cell-DINO model; for DINOv2 ViT-B/14 per channel it even increased plate information, with plate accuracy rising from 50.6% to 61.3%. The square-root variant increased the batch information in the embeddings of the channel-adaptive Cell-DINO model, with batch accuracy rising from 86.1% to 89.6%. In contrast, fine-tuning with re-imaged tiles lowered the plate accuracy of the channel-adaptive Cell-DINO model from 63.5% to between 56.7% and 57.3% in the three training runs, against 59.8% to 59.9% with standard augmentations. In the experiment on data size, the plate accuracy was 56.2% to 57.1% for the four sets and 59.5% and 60.3% with standard augmentations on the original and the 23-plate set. The two non-linear classifiers predicted the plate less accurately than logistic regression in every configuration, whereas logistic regression on 200 principal components predicted it 1 to 10 points more accurately than on 50. With all four classifiers, the frozen model carried the most plate information, followed by the model fine-tuned with standard augmentations and then the model fine-tuned with re-imaged tiles. The batch accuracy of every fine-tuned model was between 86.1% and 87.3%, close to the 86.1% of the frozen model.

### 3.5. Frozen models and profile normalisation

Table 7 lists the results of all models, and Fig. 4 summarises them. On raw profiles, the per-channel mode was more accurate than the colour mode under NSCB for all seven natural-image models. For each model, 6 to 11 treatments were predicted correctly only in the per-channel mode, against at most one only in the colour mode (*p* between 0.001 and 0.031). Under NSC the differences were smaller and significant only for DINOv2 ViT-S/14 (6 against 0, *p* = 0.031). The most accurate raw profiles came from DINOv3 ViT-L/16 per channel; they did not differ significantly from DINOv2 ViT-B/14 per channel (one discordant treatment under NSCB). ResNet-50 per channel was less accurate than DINOv2 ViT-B/14 per channel under NSCB (2 against 11, *p* = 0.022).

**Fig. 4.**
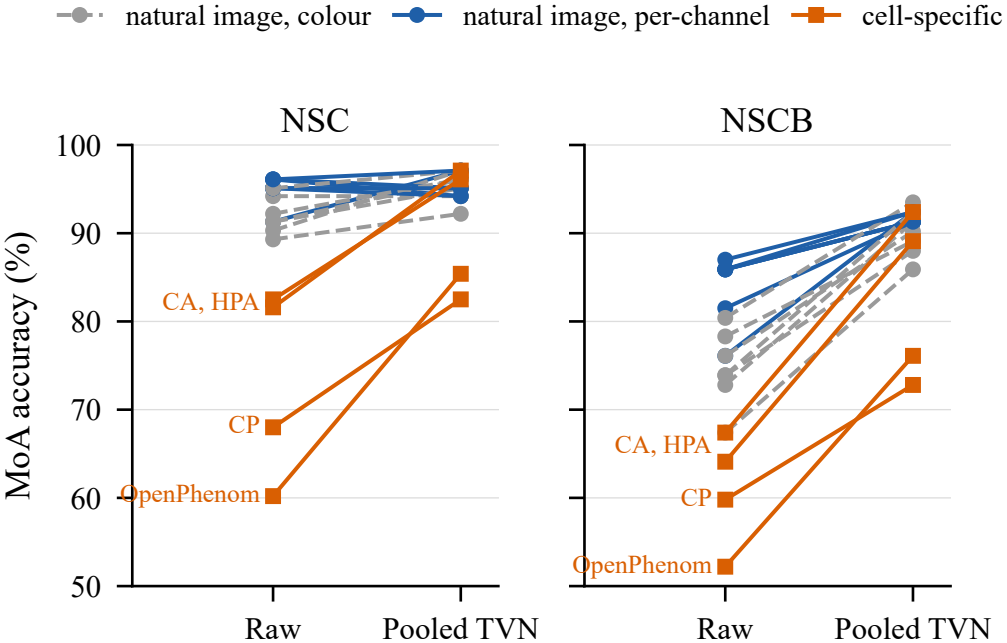
MoA accuracy with percentile scaling, raw and after pooled TVN, for the 18 configurations of Table 7. CA, HPA and CP are the Cell-DINO models.

Table S2 of the supplementary note summarises the effect of the five normalisations across the 18 configurations. Relative to raw profiles, pooled TVN raised the NSCB accuracy of all 18 configurations, and NSC accuracy fell only in three configurations, by at most 1.9 points. The gain was significant for every colour configuration (*p* ≤ 0.021), for ResNet-50 and DINOv2 ViT-S/14 per channel, for all three Cell-DINO models and for OpenPhenom. The gain was not significant for DINOv2 ViT-B/14, DINOv2 ViT-L/14 and the DINOv3 models in the per-channel mode (*p* between 0.15 and 0.27). These configurations also had the most accurate raw profiles. The other normalisations can lower accuracy sharply. Per-plate standardisation lowered NSC accuracy in all 18 configurations and NSCB accuracy in 17, for example from 76.1% to 25.0% under NSCB for ResNet-50 per channel. Per-plate TVN lowered NSC accuracy relative to raw profiles by 16 to 71 points in every configuration, although it raised NSCB accuracy in 13 configurations. On each plate, 17% to 27% of the profile components had a standard deviation, estimated from the six DMSO wells of that plate, below half the standard deviation pooled over the 330 DMSO wells. When the per-plate standard deviation was floored at half the pooled standard deviation, the NSC accuracy of per-plate standardisation rose in all 18 configurations, on average from 69.0% to 81.8%. For comparison, mean subtraction with the pooled standard deviation gave 85.2% on average, and raw profiles gave 88.9%. The two normalisations that only subtract the per-plate mean lowered the NSCB accuracy of 15 of the 18 configurations relative to raw profiles. After pooled TVN, the per-channel and colour modes no longer differed significantly for any vision transformer (*p* ≥ 0.375). Only ResNet-50 remained more accurate in the per-channel mode under NSCB (6 against 0, *p* = 0.031). At the level of compounds, the gain from pooled TVN under NSCB remained significant for the channel-adaptive and HPA Cell-DINO models, OpenPhenom and four natural-image configurations (*p* ≤ 0.047), and the lower raw accuracy of the cell-specific models against the two natural-image models remained significant under both rules (*p*≤ 0.016). The advantage of the per-channel mode on raw profiles under NSCB remained significant for three of the seven models. Of the 166 paired comparisons in the released file `results/cluster_stats.csv`, 67 have *p* < 0.05 with the McNemar test, and 34 of these also have *p* < 0.05 at the level of compounds. After pooled TVN, the fourteen natural-image configurations reached 92.2% to 97.1% under NSC and 85.9% to 93.5% under NSCB.

On raw profiles, all three Cell-DINO models were less accurate than DINOv2 ViT-B/14 per channel and DINOv3 ViT-L/16 per channel under both rules. At most one treatment was predicted correctly only by the Cell-DINO model, against 14 to 29 only by the natural-image model (*p* < 0.001). Relative to raw profiles, pooled TVN raised the accuracy of all three Cell-DINO models substantially. The channel-adaptive Cell-DINO model gained 16 treatments under NSC and 25 under NSCB, and lost 0 and 2. After pooled TVN, the channel-adaptive Cell-DINO model reached 97.1% under NSC and 92.4% under NSCB and did not differ significantly from DINOv3 ViT-L/16 per channel (2 against 2 under both rules) or DINOv2 ViT-B/14 per channel (*p* ≥ 0.5). The HPA model did not differ significantly from these two models either (*p* ≥ 0.375). The Cell Painting model remained less accurate than both (*p* ≤ 0.001). On raw profiles, OpenPhenom was the least accurate model, with 60.2% under NSC and 52.2% under NSCB. Pooled TVN raised OpenPhenom to 85.4% and 76.1% (27 against 1 and 23 against 1, *p* < 0.001), still below DINOv2 ViT-B/14 per channel under both rules (*p* ≤ 0.021).

## 4. DISCUSSION

The three ways of reducing the batch effect gave very different results. On BBBC021, fine-tuning *the model* with re-imaged tiles raised NSC accuracy on raw profiles and reduced plate information more than fine-tuning with standard augmentations. Per-plate intensity scaling, a correction *on the image*, did not significantly raise the accuracy of any frozen model. Normalisation *of the profile* with pooled TVN raised NSCB accuracy relative to raw profiles for every model. The paragraphs below discuss in turn fine-tuning, intensity correction, profile normalisation, the input mode, the pretraining data and a next step, and then the limitations of the study.

The model fine-tuned with re-imaged tiles was more accurate under NSC on raw profiles and carried less plate information than the model fine-tuned with standard augmentations. The two pipelines use the same tiles, loss and number of training steps, so the improvement does not come from the additional training but is tied to the use of re-imaged tiles instead of standard augmentations. The order of the percentile scaling is not the cause either, because the control pipeline with scaling last gave the same NSC accuracy as the initial control pipeline (Section 3.1). No single re-imaging step reproduced the gain of all six steps. The step with fewer photons was the only one that by itself raised NSC accuracy relative to the frozen model, by 4 treatments, whereas all six steps added 9 treatments. These two differences are not significant, so it cannot yet be concluded whether the gain comes from the step with fewer photons alone or from the combination of the steps. Even so, on raw profiles the fine-tuned model remained less accurate than the frozen DINOv3 ViT-L/16 per channel, significantly so under NSCB (Section 3.1). The model was fine-tuned on images of U2OS and A549 cells from JUMP, and its NSC accuracy on images of MCF-7 cells from BBBC021 rose relative to the frozen model. On the nine CPJUMP1 test plates, which have the same cell lines and stains as the training set, the fine-tuned model did not differ significantly from the frozen model (Section 3.2). On these plates every model predicted the MoA with an accuracy of at most 17.5%, so the comparison can detect only large differences. The plates of a group were also imaged in the same batch, so the imaging differences between them may be smaller than those between the ten batches of BBBC021; this study did not measure these differences. The gain on BBBC021 has therefore not been confirmed on a second set of images. Training sets three times larger or more diverse gave accuracies within one treatment of the original set, so within the range tested, with a fixed number of training steps and one training run per set, the amount of training data is not what limits the improvement. After pooled TVN, the fine-tuned models no longer differed significantly from the frozen model, because the treatments that fine-tuning corrected were almost all ones that pooled TVN had already corrected (Section 3.1). In practice, nearly every Cell Painting plate carries negative control wells, and normalisation against these wells is a routine step. With this step, fine-tuning did not significantly raise accuracy on BBBC021. On BBBC021, when each plate was centred on only one to three of its DMSO wells without whitening, the fine-tuned model was more accurate than the frozen model, including at the level of compounds, and when these wells were also used for whitening the two models no longer differed (Section 3.1). On the CPJUMP1 test plates, in the same setting, the two models did not differ significantly (Section 3.2). Fine-tuning also made the embedding itself less sensitive to the plate than the embedding of the frozen model, although the batch accuracy did not decrease (Table 6).

The image formation model explains why per-plate intensity scaling did not raise the accuracy of the cell-specific models. On the expected image, correcting the gain, offset and photon budget changes only the brightness and contrast of each channel. The per-plate scaled image and the percentile-scaled image therefore differ only by a positive affine map of each channel, and Cell-DINO and OpenPhenom remove this affine map when they standardise each tile or image (Section 2.4). These two models receive nearly the same input whether or not the image is scaled per plate. DINOv2 does not standardise each tile, so its embeddings changed more than those of Cell-DINO and OpenPhenom, but they stayed much closer than the embeddings of two random fields (Fig. 3). Even so, in the colour mode per-plate scaling lowered the NSCB accuracy of DINOv2 ViT-B/14 relative to percentile scaling (Section 3.3), and this scaling hardly reduced plate information for any model (Table 6). The square root is not an affine map, so it changes the input even of the cell-specific models; for the Cell-DINO models and OpenPhenom it changed the embeddings and lowered accuracy relative to percentile scaling, whereas for DINOv2 accuracy did not change significantly. These two transformations cannot add treatment information beyond the raw image and the DMSO images they use (Section 2.4). They could therefore help only by making the existing information easier for a model to use, but neither raised accuracy significantly for any model.

Differences between plates can come from imaging, such as noise, blur, crosstalk and uneven illumination, or from biology, such as cell density, and the available data cannot separate these two sources. Fine-tuning with re-imaged tiles is designed to reduce only the differences from imaging (Section 2.7). Pooled TVN corrects the profiles, not the images, so it reduces differences between plates whether they come from imaging or from biology. Of the corrections tested, it was the only one that raised the NSCB accuracy of every frozen model without a marked loss in NSC accuracy. The normalisations that divide by a standard deviation estimated on each plate lowered NSC accuracy relative to raw profiles, mainly because the control wells of a single plate are too few for this estimate (Sections 2.6 and 3.5). Pooled TVN estimates only the mean on each plate. Subtracting this mean without whitening lowered NSCB accuracy relative to raw profiles in most configurations (Section 3.5). This subtraction removes only a shift shared by all profiles of a plate. Accuracy rose above that of raw profiles only when the whitening was added, which down-weights the directions in which the control wells vary strongly.

As for the input mode, presenting each stain as a separate grey image improved the NSCB accuracy of the natural-image models on raw profiles compared with the colour mode. For DINOv2 ViT-B/14 this gain did not come from less plate information, because the per-channel mode carried more of it than the colour mode (Table 6). After pooled TVN, the two modes no longer differed significantly for any vision transformer.

On BBBC021, pretraining on cell images gave no advantage over pretraining on natural images. At the same ViT-L size, the two Cell-DINO models were less accurate than the natural-image DINOv2 and DINOv3 models on raw profiles, and after pooled TVN they did not differ significantly from the best of them (Section 3.5), whereas in their original evaluation on HPA images Cell-DINO outperformed DINOv2. The raw profiles of the channel-adaptive Cell-DINO model carried the most plate information (Table 6), and pooled TVN removed most of its deficit, so these profiles still retain the morphological information needed to predict the MoA. Without fine-tuning, the frozen channel-adaptive Cell-DINO model with pooled TVN reached an accuracy close to the 96% under NSC and 95% under NSCB reported by Ando et al. with other embeddings and procedures, whether the images were scaled per plate or by percentiles (Section 3.3). The results for the HPA and Cell Painting models are their accuracy on the two BBBC021 channels that match their input channels (Section 2.5). OpenPhenom was pretrained on Cell Painting images, in which *β*-tubulin is not stained and F-actin shares a channel with other stains, so its results are its accuracy on stains that partly differ from those of its pretraining.

Finally, the image formation model describes the amount of stain at each pixel, but every cell-specific model tested, including the fine-tuned one, standardises each tile or image before computing its embedding, and this step discards the amount of stain (Section 2.4). These models therefore cannot detect a change in DNA content alone, such as the doubling of DNA before cell division. A next step is a foundation model that does not standardise each tile and is further trained with an auxiliary task that predicts the DNA content of each nucleus relative to the DMSO wells of its plate. By the image formation model, on the expected image this target is the sum of the per-plate scaled DNA channel over the nucleus, because the per-plate scaling removes the gain and photon budget of the plate without measuring them (Section 2.3). The task is therefore possible on BBBC021 as well, although the gain cannot be estimated on its images.

The study has several limitations. The main results rest on a single test dataset, BBBC021, with three stains, one cell line and 103 labelled treatments. The second set of images, the nine CPJUMP1 test plates, comes from the same dataset and the same batch as the training set and contains the same compounds. On these plates every model predicted the MoA with low accuracy, and the gain over the frozen model was not reproduced (Section 3.2). The test set is small, so the McNemar test cannot tell the best configurations apart even if they truly differ (Section 2.6). The *p* values are nominal and not corrected for the number of comparisons, and the McNemar test treats the treatments as independent although many belong to the same compound. At the level of compounds, the gain from fine-tuning is carried by three or four compounds, most of it by one, and is not significant (Section 3.1), so it needs confirmation on a test set with more compounds. Plate information was measured with one classifier on the leading principal components; with more components the same classifier predicted the plate more accurately (Section 3.4), so the values in Table 6 depend on this choice. The pooled normalisations were defined after per-plate standardisation and per-plate TVN had lowered NSC accuracy relative to raw profiles in all 18 configurations on this same test set, so their gain needs confirmation on an independent dataset. Fine-tuning was tested on one model only, the channel-adaptive Cell-DINO model. Each single-step training variant was trained once, and combinations of steps were not tested. The six additional training variants and the evaluation on the CPJUMP1 test plates were added after the main results were known (Sections 2.7 and 2.8). A benefit of fine-tuning once the profiles are whitened against control wells, the usual case in practice, has not been shown, and the gain with fewer control wells comes from an exploratory analysis added after the main results were known. The parameter ranges of the re-imaging were set once without measurements of the BBBC021 plates, so it is not known whether they contain the real parameter values of the plates. The fine-tuning experiment uses plates of a single JUMP batch, and the number of training steps was fixed. In the data-size experiment each training set was trained only once; only the original set with standard augmentations was trained again, with a different validation set, and its accuracy differed from the three main runs by at most one treatment. The main JUMP dataset (cpg0016), far larger than CPJUMP1, allows training on other batches and evaluation on held-out plates with more treatments, and therefore a test of the improvement with greater statistical power.

## 5. CODE AND DATA AVAILABILITY

The code for image access, intensity scaling, feature extraction, evaluation and statistics, the Lean 4 formalisation of the theoretical results and the per-treatment predictions behind every reported accuracy are available at https://github.com/nhanta/CellPaint-VFM. The embeddings of the 3,848 BBBC021 fields for every configuration except OpenPhenom are available from Zenodo at https://doi.org/10.5281/zenodo.24653768 under the CC BY-NC 4.0 licence. BBBC021 is available from the Broad Bioimage Benchmark Collection at https://bbbc.broadinstitute.org/BBBC021 [3]. CPJUMP1 (cpg0000) is available from the Cell Painting Gallery [23, 24]. The DINOv2, DINOv3 and ResNet-50 weights were obtained through the timm library [31], the Cell-DINO and Channel-Adaptive DINO weights from Meta under the FAIR Noncommercial Research License, and the OpenPhenom weights from Hugging Face under the Recursion non-commercial licence [32]. These weights are not redistributed with our code.

## 6. COMPLIANCE WITH ETHICAL STANDARDS

This study uses only publicly available images, namely the MCF-7 human breast cancer cells of BBBC021 from the Broad Bioimage Benchmark Collection [3] and the A549 and U2OS cells of CPJUMP1 from the Cell Painting Gallery [22]. No new samples were collected, no human participants or animals were involved, and ethical approval was not required.

This work received no specific funding. Van Nhan Ta develops the commercial image-analysis software Sevplate at Omicswell. Sevplate does not use the BBBC021 images or the Cell-DINO and OpenPhenom model weights, which are licensed for non-commercial research only, and Sevplate was not evaluated in this study. The authors declare no other competing interests.

## 7. ACKNOWLEDGEMENTS

Fine-tuning and feature extraction were run on GPU sessions that Kaggle provides free of charge. The DINOv3 weights were used under the DINOv3 License, and the Cell-DINO and Channel-Adaptive DINO weights under the FAIR Noncommercial Research License provided by Meta. We used the Phenom-Beta AI model, available from Recursion Pharmaceuticals, with software documentation at www.rxrx.ai, and from NVIDIA Corporation at https://developer.nvidia.com/docs/bionemo-service/phenom-beta.html, pursuant to Recursion Pharmaceuticals’ licensing terms at https://huggingface.co/recursionpharma/OpenPhenom/blob/main/LICENSE. Under this license, Recursion Pharmaceuticals disclaims all representations and warranties with respect to such AI model. The OpenPhenom model was used without modification.

The authors used Claude Opus 5.5 (Anthropic), a large language model, as an assistant during this study. The model carried out only tasks that the authors requested, following the authors’ instructions and under their supervision for each task, and was not used as an autonomous system. The model wrote first drafts of the code for image loading, tiling, intensity scaling, feature extraction, nearest-neighbour evaluation and the statistical tests, of the conversion of the Cell-DINO checkpoints with its test against the reference code, and of the Lean 4 formalisation of the theoretical results. It also searched the literature, retrieved bibliographic records from Crossref, arXiv and the publishers, and wrote first drafts of the text. These drafts required substantial revision. The authors defined the research question, selected the dataset, backbones and evaluation protocol, and provided the computing resources. The authors reviewed the code and the proofs, found and corrected errors in the drafts, including errors in the statements and derivations, in the description of the data and in the terminology, and rewrote much of the text. The authors also decided the structure of the paper, including the order of the Methods, the form of the assumptions and the division of the theory between the main text and the supplementary note. The authors checked every reference against its original record. One author used ChatGPT (GPT-6.2, OpenAI) to produce review notes on the manuscript, grouped by type of issue; every change made in response to these notes was checked by the authors against the manuscript, the code and the original result files. All experiments were run according to the authors’ design and at their request, on computing resources provided by the authors. The authors made all scientific decisions and interpretations of the results, and take full responsibility for the content of this paper.

## Notes

https://github.com/nhanta/CellPaint-VFM

https://doi.org/10.5281/zenodo.24653768

https://bbbc.broadinstitute.org/BBBC021

https://github.com/broadinstitute/cellpainting-gallery

### Summary of Updates

Four analyses added. (1) Paired comparisons repeated at the level of compounds. (2) Evaluation with one to three control wells per plate. (3) Six additional training variants, new Table 3. (4) Evaluation on nine CPJUMP1 plates not used for training, new Table 4, where the fine-tuned and frozen models did not differ. Abstract, Introduction, Discussion and limitations updated. One count corrected in Section 3.1. Sections and tables renumbered. Supplemental file updated.

