## Supplementary note for "Batch-effect correction for foundation-model cell profiling with an image formation model"


**Correspondence with the main text.** Proposition 1 justifies step 5 of the re-imaging in Section 2.7 of the main text. Theorem 1 is the statement in Section 2.4 that no processing of the images adds information about the treatment. Lemma 1 and Corollary 1 are the formal version of the calculation in Section 2.4 showing that percentile scaling and per-tile standardisation remove positive affine maps. Theorem 2 and the example after it show that a model invariant to brightness cannot distinguish a field from the same field with twice the DNA. Section 6 gives two details of the methods of Section 2.7 of the main text, the estimation of the gain on the JUMP images and the architecture of the channel-adaptive Cell-DINO model. Tables S1 and S2 at the end list the combinations of corrections that were tested (Section 2.6 of the main text) and the effect of the five profile normalisations (Sections 2.6 and 3.5).

#### 1 Setting and assumptions

For channel $c$ and pixel $u$ the intensity, that is the grey level stored in the image file, is modelled as

$$I_c(u) = g_c N_c(u) + b_c + \varepsilon_c(u), \qquad N_c(u) \sim \mathrm{Poisson}\Big(t_c \big(h_c * \textstyle\sum_k M_{ck}\rho_k\big)(u)\Big), \qquad \varepsilon_c(u) \sim \mathcal{N}(0, \sigma_c^2), \tag{1}$$

with all photon counts and read-noise terms independent given $\rho$. Here $\rho_k$ is the spatial density of stain $k$, $M$ is the crosstalk matrix, $h_c$ is the point spread function, $t_c$ is the photon budget, the mean number of photoelectrons per unit of stain, which depends on exposure, illumination and the fraction of the light that is collected and registered, $N_c(u)$ is the photoelectron count, $g_c$ is the gain in grey levels per photoelectron, $b_c$ is the offset and $\sigma_c$ is the read noise. Let $\theta = (g, b, \sigma, t, h, M)$ denote the imaging parameters of a plate. This is Assumption A1; it combines Assumptions 1 to 3 of the main text.

Assumption A2 states that the conditional law of the biological state $\rho$ given the treatment $s$ does not depend on the plate; it is Assumption 4 of the main text. A2 excludes biological batch effects such as differences in cell passage or seeding density, so every result below concerns the part of the batch effect that is produced by imaging.

For the formal statements let $S$ be the set of treatments, $\Theta$ the set of plates and $X$ the set of recorded images. A digital image with a fixed number of pixels and 16-bit values belongs to a finite set, so we take $S$, $\Theta$ and $X$ finite. A Markov kernel $K$ from $\alpha$ to $\beta$ is a nonnegative function $K(b \mid a)$ with $\sum_b K(b \mid a) = 1$ for every $a$. Let $Q_\theta(x \mid s)$ be the law of the recorded image on plate $\theta$ given treatment $s$, and let $D_\theta(x' \mid x)$ be a Markov kernel that processes images of plate $\theta$. It may be deterministic, for example a scaling or a square root, or random, for example a re-imaging. The law of the processed image is

$$P_\theta(x' \mid s) = \sum_x Q_\theta(x \mid s)\, D_\theta(x' \mid x). \tag{2}$$

#### 2 Lowering the photon budget

**Proposition 1** (Poisson thinning)**.** *If* $N \sim \mathrm{Poisson}(r)$ *and, given* $N$, $K \sim \mathrm{Binomial}(N, q)$, *then* $K \sim \mathrm{Poisson}(qr)$, *that is,* $\sum_{n \geq 0} e^{-r} \frac{r^n}{n!} \binom{n}{k} q^k (1-q)^{n-k} = e^{-qr} \frac{(qr)^k}{k!}$ *for every* $k \geq 0$.

*Lean: `poisson_thinning`.*

*Proof.* Terms with $n < k$ vanish because $\binom{n}{k} = 0$. Setting $n = m + k$ and using $\binom{m+k}{k}\, m!\, k! = (m + k)!$, the term equals $e^{-r} \frac{(qr)^k}{k!} \cdot \frac{((1-q)r)^m}{m!}$. Summing the exponential series over $m$ gives $e^{-r} \frac{(qr)^k}{k!} e^{(1-q)r} = e^{-qr} \frac{(qr)^k}{k!}$. $\square$

Keeping each photoelectron independently with probability $q$ therefore turns photoelectron counts that are Poisson distributed with photon budget $t$ into counts that are Poisson distributed with photon budget $qt$. Step 5 of the re-imaging in the main text applies this to $N = (I - b)/g$. Step 5 draws $q$ once per tile, so the statement holds given $q$; over tiles the counts follow a mixture of Poisson laws. In recorded images the count is observed only through $gN + b + \varepsilon$, and steps 2 to 4 mix, blur and modulate the image before step 5, so the result is Poisson only approximately.

#### 3 No processing adds information

**Theorem 1** (no information is added)**.** *Let $\ell(s, a)$ be any loss, $\pi$ any weights on $S$, and $\delta$ any randomised decision rule that reads processed images. The rule $\delta \circ D_\theta$, which first processes and then applies $\delta$, reads raw images and has the same risk, since $\sum_s \pi(s) \sum_x Q_\theta(x \mid s) \sum_a (\delta \circ D_\theta)(a \mid x) \ell(s, a) = \sum_s \pi(s) \sum_{x'} P_\theta(x' \mid s) \sum_a \delta(a \mid x') \ell(s, a)$. Hence the minimum risk from raw images is at most the minimum risk from processed images.*

*Lean: `blackwell`.*

*Proof.* With $(\delta \circ D_\theta)(a \mid x) = \sum_{x'} D_\theta(x' \mid x) \delta(a \mid x')$, both sides equal $\sum_s \pi(s) \sum_x \sum_{x'} \sum_a Q_\theta(x \mid s) D_\theta(x' \mid x) \delta(a \mid x') \ell(s, a)$ after exchanging finite sums. The composed kernel is a Markov kernel because its entries are nonnegative and $\sum_a \sum_{x'} D_\theta(x' \mid x) \delta(a \mid x') = \sum_{x'} D_\theta(x' \mid x) = 1$. $\square$

Theorem 1 is the garbling direction of Blackwell's comparison of experiments [1]. It uses no property of $D_\theta$ other than being a Markov kernel, so it holds for the per-plate scaling and its square-root version. The per-plate scaling uses the DMSO fields of the plate as well as the field itself, so for this scaling $x$ stands for the field together with those DMSO fields, and the theorem compares the scaled image with this pair, not with the field alone. A processing can help a particular model only by making the information already in the image easier for that model to use.

#### 4 Affine invariance of the intensity scalings

For one channel of a field, let $I(u)$ be the intensity at pixel $u$, $q_p$ the $p$th percentile of $\{I(u)\}$, and $[x]_0^1 = \min\{1, \max\{0, x\}\}$. Percentile scaling, written $P(I)$ in the main text and $\mathcal{P}(I)$ here to avoid confusion with the laws $P_\theta$, is $\mathcal{P}(I) = [(I - q_1)/(q_{99.9} - q_1)]_0^1$, and the per-plate scaling of the main text is $\tilde{I} = [\max(I - \hat{b}, 0)/(k\, y_{\max})]_0^1$ with constants $\hat{b}$, $k > 0$ and $y_{\max} > 0$.

**Lemma 1** (affine invariance)**.** *Let $a > 0$ and $d \in \mathbb{R}$. (a) If $q_{99.9} > q_1$, then $\mathcal{P}(aI + d) = \mathcal{P}(I)$. (b) Let $Z(x) = \big(x - \mu(x)\big)/\varsigma(x)$ be the standardisation by the mean $\mu$ and standard deviation $\varsigma$ of $x$ itself, which Cell-DINO applies to each channel of each tile and OpenPhenom to each channel of each image. If $\varsigma(x) > 0$, then $Z(ax + d) = Z(x)$.*

*Proof.* (a) The map $x \mapsto ax + d$ with $a > 0$ preserves the order of the values, so the $p$th percentile of $aI + d$ is $a\, q_p + d$. Hence $\big((aI + d) - (a\, q_1 + d)\big)/\big((a\, q_{99.9} + d) - (a\, q_1 + d)\big) = (I - q_1)/(q_{99.9} - q_1)$, and clipping is applied to the same value. (b) $\mu(ax + d) = a\, \mu(x) + d$ and $\varsigma(ax + d) = a\, \varsigma(x)$, so $Z(ax + d) = \big(ax + d - a\, \mu(x) - d\big)/\big(a\, \varsigma(x)\big) = Z(x)$. $\square$

**Corollary 1.** *For every field with $q_{99.9} > q_1$ there are $\lambda > 0$ and $\kappa$ such that $\tilde{I}(u) = \lambda \mathcal{P}(I)(u) + \kappa$ at every pixel $u$ clipped by neither scaling. On a tile, or for OpenPhenom an image, in which no pixel is clipped by either scaling and $\varsigma > 0$, the inputs under per-plate and percentile scaling are therefore identical after the standardisation $Z$. A clipped pixel changes the mean and standard deviation of the whole tile, so when pixels are clipped the two inputs can differ at every pixel of the tile.*

*Proof.* On pixels that are not clipped, both $\mathcal{P}(I)$ and $\tilde{I}$ are positive affine maps of $I$, so each is a positive affine map of the other. On a tile without clipped pixels this holds at every pixel, and part (b) of the lemma gives the identity after $Z$. Clipping changes $\mu$ and $\varsigma$, which enter $Z$ at every pixel. $\square$

Both scalings clip some pixels by construction. Percentile scaling clips the pixels below $q_1$ and above $q_{99.9}$, about 1.1% of the pixels of a field, and the per-plate scaling clips the pixels below $\hat{b}$ and those scaled above 1. Exact identity of the two inputs is therefore the exception, and Section 3.3 of the main text measures the remaining difference on the embeddings.

#### 5 Invariances that destroy biological information

**Theorem 2** (invariance and confusion)**.** *Let $f$ be a representation and $T$ a transformation with $f(Tx) = f(x)$ for all $x$. For any classifier $g$ and any classes $s_1 \neq s_2$, either $g(f(x)) \neq s_1$ or $g(f(Tx)) \neq s_2$. If $(x, s_1)$ and $(Tx, s_2)$ have probabilities $w_1$ and $w_2$, the error of $g \circ f$ is at least $\min(w_1, w_2)$.*
*Lean: `invariant_confuses`, `scale_invariant_confuses`, `channel_gain_confuses`, `scale_invariant_error`.*

*Proof.* If $g(f(x)) = s_1$ then $g(f(Tx)) = g(f(x)) = s_1 \neq s_2$. The weighted form follows because at least one of the two pairs is misclassified. $\square$

Under (1) the integrated intensity of the DNA channel over a nucleus is proportional to its DNA content, so in the noise-free form of (1), after the offset is subtracted and if there is no crosstalk between the DNA channel and the other channels in either direction, doubling the DNA channel of a field $x$ gives the field $Tx$ of a population whose cells have duplicated their DNA, with the same nuclear shapes as the cells of $x$, which have not. Per-channel normalisation between intensity percentiles and per-channel standardisation make a representation invariant to a separate positive gain on each channel, so they satisfy the hypothesis of Theorem 2 with this $T$ and map $x$ and $Tx$ to the same input. Brightness augmentation during training only pushes a representation towards this invariance and does not guarantee it. A linear statistic $L$ that keeps absolute intensity, for example the background-corrected sum of nuclear DNA intensity, divided by the plate gain $g$ to give a photoelectron count, which still depends on the photon budget of the plate, satisfies $L(Tx)/g = 2L(x)/g \neq L(x)/g$ whenever $L(x) \neq 0$ (in Lean, `calibrated_separates`). With noise the two inputs are no longer identical, and Theorem 2 then applies to the noise-free component.

*Remark* 1 (scope of the machine-checked proofs). Proposition 1 and Theorems 1 and 2 are checked in Lean; Theorems 1 and 2 for finite sets, which include all recorded digital images. Lemma 1 and Corollary 1 are not machine-checked. For continuous-valued images the proof of Theorem 1 holds with sums replaced by integrals by the Fubini-Tonelli theorem, and this extension is not machine-checked. The Lean files build against Mathlib, and `Check.lean` prints the axioms used by every result; all of them depend only on `propext`, `Classical.choice` and `Quot.sound`, so no proof uses `sorry`.

#### 6 Details of the methods

**Estimation of the gain on the JUMP images.** Each DMSO field is divided into blocks of $8 \times 8$ pixels, and each block gives the mean $\mu$ and the variance $v$ of its pixels. The variance is not computed from the pixel values directly but from a residual, the difference between each pixel and the mean of the $3 \times 3$ pixels around it. This subtraction removes the part of the signal that changes slowly within the block, such as a gradual slope in brightness, so that this part is not counted as noise. For noise that is independent between pixels the residual has $8/9$ of the noise variance, so the residual is divided by $\sqrt{8/9}$ before $v$ is computed. Blocks with a pixel above 95% of the largest recordable value are discarded. Only the blocks whose mean lies between the 1st percentile and the median of the block means are used, because blocks on cells are usually brighter than background blocks. This range is divided into 20 equal intervals, and within each interval only the 20% of blocks with the lowest variance are kept, to remove dark blocks that still touch the edge of a cell. In each interval with at least 20 blocks, the median of $\mu$ and the median of $v$ over the kept blocks give one point. Because only the blocks with the lowest variance are kept, this median is smaller than the true noise variance. On simulated white noise the same selection gives a median of 0.76 times the true variance, so every value of $v$ is divided by 0.76. The gain is the slope of the weighted least-squares line through these at most 20 points, each weighted by its number of kept blocks. The code is `estimate_noise` in `cpvfm/physics.py`.

**Architecture of the channel-adaptive Cell-DINO model.** The model is a ViT-L/16 vision transformer that takes one channel of the tile at a time. The single-channel tile is resized to $224 \times 224$ pixels and standardised by its own mean and standard deviation. The image is divided into $14 \times 14 = 196$ patches of $16 \times 16$ pixels, and a linear projection turns the 256 pixel values of each patch into a 1024-dimensional vector, a patch token. The model adds a class token, which belongs to no patch, and adds a learned position embedding to every token, giving 197 tokens. The tokens pass through 24 Transformer blocks with the same structure. In each block, the tokens are first layer-normalised (LayerNorm) and then pass through multi-head attention with 16 heads, which lets every token draw information from all others. Attention uses two weight matrices. The qkv projection, of size $3072 \times 1024$, produces the query, key and value of every token, and the output projection proj, of size $1024 \times 1024$, combines the outputs of the 16 heads. The tokens are then layer-normalised again and pass through a two-layer network $1024 \to 4096 \to 1024$. The outputs of attention and of the two-layer network are each multiplied by a learned factor per dimension (LayerScale) and added to the token that entered attention or the two-layer network, so each block adds only a change to the token instead of rebuilding it. A final LayerNorm follows the last block, and the embedding of one channel is the class token concatenated with the mean of the 196 patch tokens, 2048 dimensions. The model has 302.8 million parameters. The low-rank adapters of the main text sit at the qkv and proj projections of all 24 blocks.

### Supplementary tables

Table S1: Combinations tested. Each row gives one choice at each of the three steps of the profiling pipeline (Fig. 2d of the main text); corrections (1) per-plate scaling, (2) fine-tuned foundation model and (3) pooled TVN are defined in Section 2.6 of the main text. Table numbers refer to the main text.

| Correction | Scaling | Foundation model | Profile | Applied to | Results |
| --- | --- | --- | --- | --- | --- |
| none | percentile | frozen | raw | all 18 | Table 5 |
| (3) | percentile | frozen | pooled TVN | all 18 | Table 5 |
| (1) | per-plate[a] | frozen | raw | 4 models[b] | Table 3 |
| (1) and (3) | per-plate[a] | frozen | pooled TVN | 4 models[b] | Table 3 |
| (2) | percentile | fine-tuned | raw | CA | Tables 1, 2 |
| (2) and (3) | percentile | fine-tuned | pooled TVN | CA | Tables 1, 2 |
| (1) and (2) | not tested | | | | |

[a] with and without the square root. [b] DINOv2 ViT-B/14 in colour and per-channel mode, Cell-DINO CA, Cell-DINO HPA and OpenPhenom.

Table S2: Change in accuracy relative to raw profiles (percentage points) when profiles are normalised against the DMSO wells, over the 18 configurations of Table 5 of the main text. Low and high are the smallest and largest changes over the 18 configurations; the last column counts the configurations whose NSCB accuracy rose and fell.

| | NSC | | NSCB | | NSCB |
| --- | --- | --- | --- | --- | --- |
| Normalisation | low | high | low | high | up/down |
| Per-plate standardisation | −68.0 | −8.7 | −51.1 | 0.0 | 0/17 |
| Per-plate TVN | −70.9 | −16.5 | −54.3 | +23.9 | 13/4 |
| Mean subtraction | −11.7 | +5.8 | −14.1 | +3.3 | 3/15 |
| Mean subtraction, pooled standard deviation | −9.7 | +7.8 | −12.0 | +3.3 | 1/15 |
| Pooled TVN | −1.9 | +25.2 | +5.4 | +25.0 | 18/0 |
